# Tonic signaling in CAR T cells drives NF-κB-dependent downregulation of cytokine receptors

**DOI:** 10.64898/2026.12.21.775828

**Authors:** Liliana K. Thron, Maxwell E. Cantor, Liangjun Wang, Pongthorn Pumtang-On, Mary S. Pampusch, Beau R. Webber, David A. Largaespada, Pamela J. Skinner, Branden S. Moriarity

## Abstract

Chimeric antigen receptor (CAR) T cells are an established immunotherapy, with seven approved products. A key engineering challenge is balancing tonic signaling, antigen-independent receptor activity, which supports survival at low levels but drives dysfunction and premature exhaustion when excessive. Here, we characterize its underexplored effect on cytokine receptor expression. CAR engineering consistently downregulated CCR5 at both protein and RNA levels, independent of engineering methods. Downregulation correlated with the fraction of CAR-expressing cells and affected both transduced and non-transduced cells. RNA sequencing, surface proteomics, and next-generation ELISA identified broad expression changes and significant antigen-independent activation of NF-κB signaling in CAR-engineered cells, accompanied by increased pro-inflammatory cytokine and chemokine production. NF-κB activation and chemokine induction preceded time-dependent changes in cytokine receptor expression. These findings suggest that cytokine overproduction drives receptor desensitization through G protein-coupled receptor feedback. Reducing tonic signaling restored receptor expression, implicating tonic signaling in NF-κB activation. Together, these results reveal an additional consequence of tonic signaling and may inform the design of safer, more effective cell therapies.

**Graphical Abstract:** 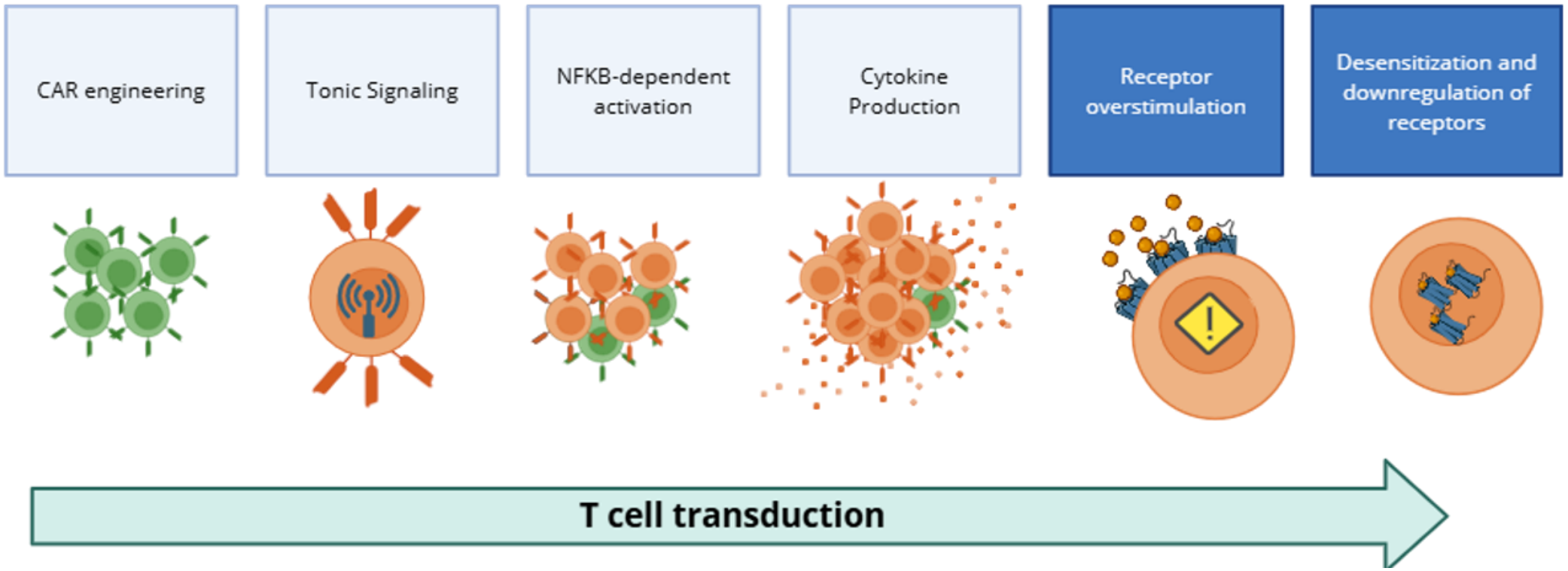

## Introduction

Chimeric Antigen Receptor (CAR) T-cells are the most studied and well-established type of immune cell therapy, with seven clinically-approved therapeutics and over 1500 active clinical trials^1^. As CAR T cell technology has continued to evolve, these therapies have become more complex, often involving the expression of multiple transgenes and simultaneously making modifications to multiple other genes in the host genome^2^. One of the major engineering challenges with CAR T cell therapies is balancing levels of tonic signaling: the activation of signaling pathways by receptors in the absence of antigen. Clustering of CAR receptors on the cell surface can lead to tonic signaling, where basal signaling can occur through the CAR molecule in the absence of antigen^3^. Low levels of tonic signaling are considered a positive driver of cellular fitness, as basal signaling promotes cell homeostasis, survival, and differentiation, all of which prime T cells for rapid response to antigen^4^. This signaling level must be carefully tuned, as too much tonic signaling can lead to premature exhaustion and reduce efficacy^5–7^, and exhaustion driven by tonic signaling is considered to be one of the major limiting factors of CAR T cell efficacy^8–10^ . There is therefore a need to characterize the full range of effects of tonic signaling on cell therapies and the exact levels of tonic signaling that are optimal.

Our group has published numerous studies using CAR cell therapies to treat human immunodeficiency virus (HIV)^11–18^, primarily utilizing a second-generation bispecific CAR containing the HIV binding domain of CD4 linked to the carbohydrate recognition domain of mannose-binding lectin (MBL), both with high specificity for the HIV Envelope (Env) glycoprotein^19^. We have shown that engineering T cells with this CAR and CXCR5 allows CAR T cells to migrate to B cell follicles within lymph nodes^12^, a known viral reservoir location, and target infected cells^14^. One caveat with using CAR T cells for treating HIV is that CD4+ CAR T cells are themselves susceptible to HIV infection, therefore potentially introducing a new target population for HIV infection^15,20^. Since a combination of CD4+ and CD8+ CAR T cells in infusion products leads to more favorable treatment outcomes compared to CD8+ T cells alone, there is a desire to develop CAR/CXCR5 T cells that are resistant to HIV infection, without removing CD4+ cells from the infusion product^21^. One potential mechanism by which cells can be made resistant is to knock out CCR5, a chemokine receptor that drives T cell migration to sites of inflammation, and a co-receptor for HIV viral entry. Previous studies have demonstrated that knocking out CCR5 renders cells resistant to HIV infection^20,22–25^.

Through our work developing CCR5 knock out CAR T cells, we uncovered a previously overlooked effect of tonic signaling on the impact of receptor expression in our engineered cells. Engineering with CAR constructs led to consistent protein and RNA level reduction of the chemokine receptor CCR5, regardless of the engineering method used. This downregulation was dependent on the percentage of cells expressing CAR in culture, and both transduced and non-transduced cells were impacted. To investigate this further, we performed RNAseq, surface proteomics, and nucleic acid-linked enzyme-Linked Immunosorbent Assay / bead-based sandwich immunoassay (nELISA) to identify genes and proteins that were up- and down-regulated by CAR-derived tonic signaling, and the effects of reducing tonic signalling by increasing ionic concentration in ex vivo cell culture. Results showed that with no antigen present, CAR-engineered cells upregulated NF-κB signaling compared to mock cells. This activation led to elevated cytokine levels in the cell culture medium of CAR-engineered conditions. Furthermore, we found a time-dependent relationship between the upregulation of cytokine production and the subsequent downregulation of cytokine receptors. These data suggest that the overexpression of cytokines driven by NF-κB leads to receptor desensitization across all cells in culture through GPCR feedback mechanisms. Finally, we show that reducing tonic signaling restored receptor expression on CAR engineered cells, indicating that tonic signaling caused the NF-κB activation. These findings broaden our understanding and can inform the design of safer and more efficacious cell therapies.

## Results

### CCR5 is downregulated at the RNA, protein, and functional level in HIV-CAR/CXCR5 transduced T cells

To develop an HIV-targeting CAR T cell therapy resistant to HIV infection, we used a combination of gammaretroviral engineering and adenine base editing to generate HIV-CAR/CXCR5 T cells that also had CCR5 knocked out **(Fig. 1a-b)**. As controls, engineered CAR/CXCR5 T cells with no CCR5 gRNA or ABE and mock-engineered T cells were used, which were cultured in the same conditions but unedited. The CAR/CXCR5 CCR5^KO^ and CAR/CXCR5 conditions had transduction efficiencies of 83.2 and 85.2%, respectively **(Fig. S1a)**. Surprisingly, CCR5 was reduced in both CAR T conditions compared to mock T cells, regardless of whether CCR5 was knocked out, and this occurred at both the RNA and protein levels **(Fig. 1c-d)**. A resistance assay was also performed to determine the susceptibility of the CAR T cells to HIV infection. In this assay, CD4+ CAR T cells were isolated and infected with HIV. After 48 hours, the levels of HIV p24 antigen were detected by flow cytometry. CAR T cells with and without CCR5 KO both had reduced levels of infection compared to mock-engineered T cells **(Fig. 1e)**, further suggesting that CCR5 is functionally removed from the surface of CAR/CXCR5 T cells regardless of whether or not CCR5 was knocked out.

**Figure 1:**
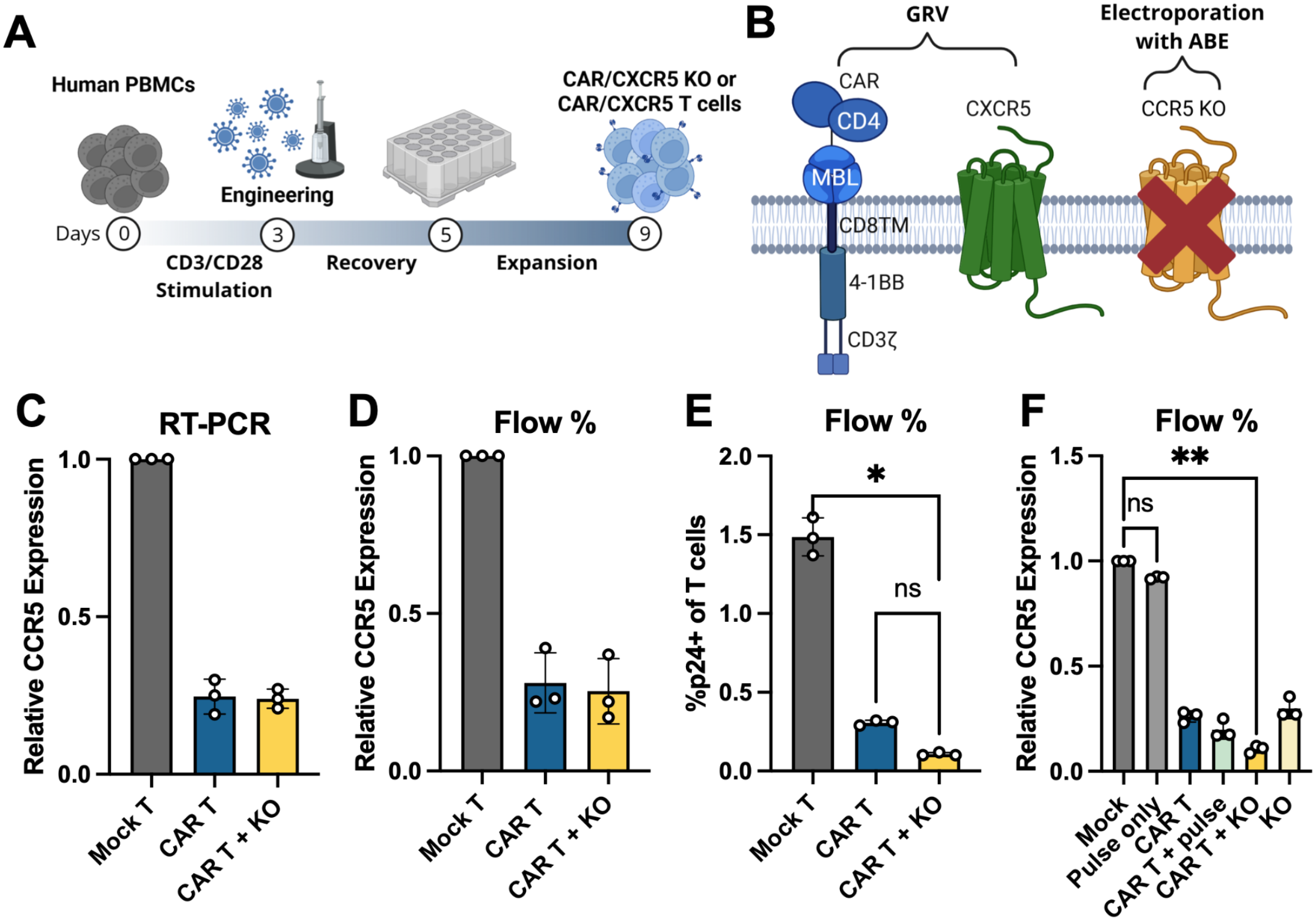
CCR5 is downregulated in CAR T cells with or without CCR5 knockout. A) Overview of T cell engineering: Human PBMCs were stimulated with anti-CD3 and anti-CD28 antibodies. 48 hours later, they were engineered with gammaretrovirus and electroporated with or without ABE and gRNA for CCR5. They were then rested for 48 hours and expanded for an additional 5 days. B) Diagram of the cell surface of engineered cells showing the expression of transgenic CAR and CXCR5 molecules, and the knockout of CCR5. C) RT-PCR to detect CCR5 RNA levels in mock cells, CAR cells, or CAR cells with CCR5 knocked out. Values are normalized to mock T cells. D) Flow cytometry to detect CCR5+ cells. Vales are gated on lymphocytes, singlets, alive cells, CD3+, CCR5+, and then normalized to mock cells. E) Mock, CAR, and CAR KO cells were evaluated in a resistance assay to determine their susceptibility to HIV infection. Cells were spinoculated with HIV and then cultured for 48 hours, at which point flow cytometry was used to detect % HIV P24+ cells as a marker of infection. The assay was run in technical triplicate. F) CCR5+ cells were detected via flow cytometry. Cells were engineered with combinations of ABE KO of CCR5 and CAR/CXR5 gammaretrovirus. Cells that were electroporated with no gRNA or ABE (pulse only) and mock cells were also included. All samples were normalized to mock. Kruskal-Wallis tests with Dunn’s multiple comparisons tests were performed where applicable, with single stars indicating p<0.05 and double stars indicating p<0.005. Mean and standard deviation shown.

We initially hypothesized that the electroporation process used to introduce ABE and CCR5 gRNA may be responsible for the reduction in CCR5 levels. To evaluate this hypothesis, CCR5 expression levels of T cells that either did or did not receive electroporation, CCR5 knock out, and CAR/CXCR5 were examined **(Fig. 1f)**. All conditions engineered with the virus had transduction efficiencies >80% **(Fig. S1b)**. Cells that only received electroporation did not show reduced CCR5 levels compared to mock T cells; however, we found that any cells that received CAR/CXCR5 gammaretrovirus had CCR5 levels that were reduced to levels comparable to those of CCR5 knockout. This finding suggested that introduction of the CAR/CXCR5 gammaretrovirus to cells was sufficient to reduce CCR5 expression, perhaps either due to the process of viral transduction itself or the expression of transgenes.

### CAR engineering is associated with decreased CCR5 expression regardless of engineering method or CAR type

To determine the cause of the reduction in CCR5, we performed a large-scale engineering assay with three human PBMC donors. We evaluated gammaretrovirus transduction with multiplicity of infection (MOI) of 0.1 and 0.5, lentivirus transduction with MOI of 1 and 10, and transposon mediated transduction. We also evaluated cells transduced with a different CAR (CD19 targeting), two different CARs, CARs with either 41BB or CD28 signaling domains, and only CAR or only CXCR5. For the sake of brevity, engineering conditions are abbreviated by initials for CAR type (HIV or CD19, BB for 4-1BB or 28 for CD28), other included molecules (CX for CXCR5, GFP), and engineering type (G for gammaretrovirus, L for lentivirus, T for transposon, with numbers representing the multiplicity of infection (MOI) for gammaretroviral transduction) (**Fig. 2a**).

**Figure 2:**
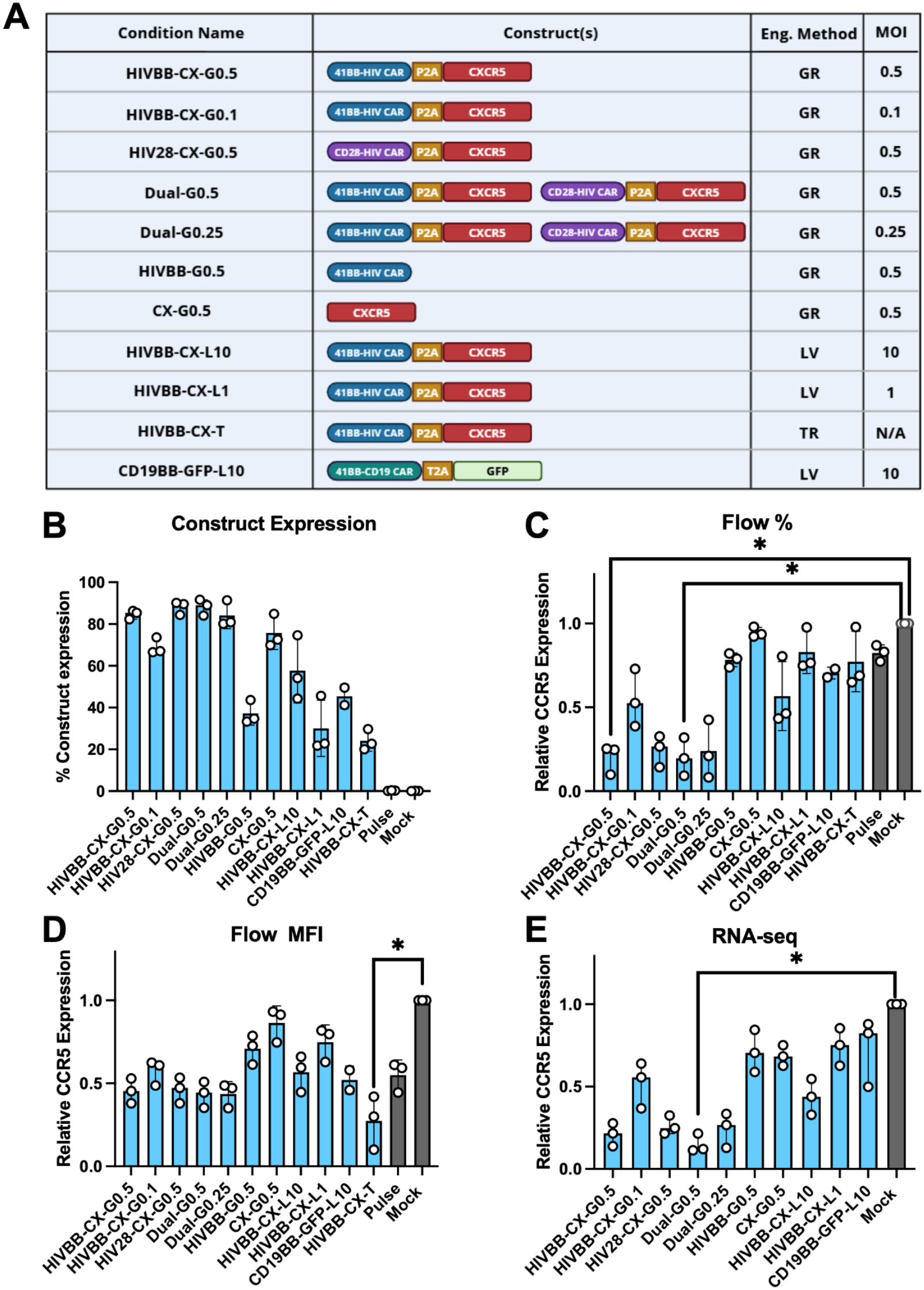
CCR5 reduction compared to construct expression rates. A) Construct key outlining the different engineering conditions. B) Percent of cells expressing respective constructs by flow cytometry. Construct expression is measured by antibodies against MBL (HIV-CAR), CXCR5, or through GFP expression. C) Percent of cells expressing CCR5 and D) MFI of cells expressing CCR5 were detected by flow cytometry and gated as previously described. All values are normalized to mock. E) CCR5 RNA levels were detected using RNA-seq and normalized to mock. Experiments were conducted using three human PBMC donors, mean and standard deviation shown. Kruskal-Wallis tests with Dunn’s multiple comparisons tests were performed where applicable, with stars indicating p<0.05.

By altering the MOI of viral conditions, we generated multiple sets of conditions where the same construct was expressed with different engineering efficiencies (ie HIVBB-CX-G0.5 and HIVBB-CX-G0.1; HIVBB-CX-L10 and HIVBB-CX-L1) (**Fig. 2b**). In these paired conditions, we found that increased construct expression was associated with decreased CCR5 levels (**Fig. 2b-e**). Due to these findings, we made efforts to control for construct expression rates when making comparisons between other conditions.

To determine if the reduction in CCR5 was specific to gammaretroviral transduction, we compared cells engineered with the HIV-CAR/CXCR5 construct using gammaretrovirus or lentivirus engineering. HIVBB-CX-G0.1 (gammaretrovirus MOI 0.1) and HIVBB-CX-L10 (lentivirus MOI 10) had similar construct expression levels (Fig. 2a), and both showed similar reductions in CCR5 percentage, MFI, and RNA counts per million (CPM) compared to mock (**Fig. 2b-e**). We also evaluated CCR5 protein levels after transducing cells using non-viral transposon-mediated engineering (HIVBB-CX-T). As these cells required electroporation for engineering, a zap only control was also included for comparison(**Fig. 2b-e**). The results showed similar relatively low engineering efficiency to HIVBB-CX-L1 (lentivirus MOI 1), modest reductions in percent of cells expressing CCR5, and the greatest reduction in MFI of all methods evaluated **(Fig. 2b-d)**. IT should be noted that the zap only condition also led to a reduction in CCR5 % and MFI expression compared to mock cells, however the transposon engineered condition showed even further reductions beyond the levels of the zap control **(Fig. 2b-e)**. These findings show that, gammaretrovirus, lentivirus and transposon mediated transduction all led to reductions in CCR5 demonstrating the reductions were not specific to gamaretroviral transduction.

To determine if the reduction in CCR5 was being caused by the HIV-CAR portion of our constructs, CXCR5, or both molecules, we compared the HIV-CAR/CXCR5 construct with constructs containing HIV-CAR alone and CXCR5 alone constructs (**Fig. 2b-e**). First, we compared HIV-CAR alone (HIVBB-G0.5) with HIV-CAR/CXCR5 (HIVBB-CX-L1), which had similar construct expression rates. Both conditions led to similar reductions in CCR5 (**Fig. 2b-e)**. Comparing CXCR5 alone (CX-G0.5) with HIV-CAR/CXCR5 (HIVBB-CX-G0.5), showed that CXCR5 alone made less of an impact on percent CCR5 expression, MFI, and RNA levels (p=0.1 for all), despite having similar construct expression (**Fig. 2b-e)**, although CXCR5 also showed modest reduction in CCR5 mRNA expression compared to mock.

Next, we wanted to determine if the reduction in CCR5 was specific to the HIV-CAR or applied to CARs with other antigen recognition domains as well, so we compared the HIV-CAR construct to a CD19-GFP CAR construct. HIVBB-CX-G0.5 and CD19BB-GFP-L10 were similar in construct expression rate **(Fig. 2a)**, and they both showed similar reductions in CCR5 at the protein level, with CCR5 in the CD19 CAR expressing cells being slightly higher at the RNA expression level (**Fig. 2b-e**). These data suggest that reductions in CCR5 are exacerbated by CAR expression regardless of the antigen recognition domain of the CAR.

Finally, we wanted to determine if different CAR costimulatory domains altered the impact of CAR on CCR5 expression. We compared cells engineered with an HIV-CAR/CXCR5 construct containing either the 4-1BB or CD28 costimulatory domain (HIVBB-CX-G0.5, HIV28-CX-G0.5), as well as cells engineered with both constructs (Dual-G0.5, Dual-G0.25) **(Fig. 2b-e)**. All four of these conditions had comparable engineering efficiencies and comparable reductions in CCR5 expression, indicating that changing co-stimulatory domains is not sufficient to prevent reductions in CCR5 expression **(Fig. 2b-e)**.

In addition to CCR5 expression, we examined the phenotype of cells from each condition by flow cytometry looking at activation (CD69, CD25, CD28) and exhaustion (PD-1, TIM-3, Lag-3) marker expression. In general, conditions with more CAR engineered cells showed increased expression of activation markers and exhaustion markers, with HIV-CAR conditions showing heightened activation and exhaustion compared to CD19-CAR conditions (**SFig. 2**). HIV-CAR conditions with CD28 co-stimulatory domains showed increased expression of activation and exhaustion markers compared to 41BB, and CAR conditions showed higher expression of both marker subsets compared to CXCR5 alone. These findings align with previous literature suggesting that tonic signalling of CARs, especially CD28 containing CARs, can lead to increased exhaustion and activation.

### Transduction efficiency negatively correlates with CCR5 expression in transduced and non-transduced T cells

Because the construct expression levels of engineered cells was associated with CCR5 downregulation, we wanted to determine if the observed reductions correlate most closely with the percentage of cells in the population expressing CAR, the amount of CAR molecules expressed on the surface of engineered cells (MFI), or the number of integrated viral genomes (VCN). A matrix was developed using data from all of the HIV-CAR/CXCR5 conditions with varying engineering efficiencies and mock, comparing CAR percent, CAR MFI, and CAR VCN with frequency of CCR5 protein expression, CCR5 MFI, and CCR5 mRNA expression (**Fig. 3a-c**). Although it was initially suspected that CAR surface expression would be the most strongly correlated with CCR5 down regulation, instead it was the frequency of cells expressing CAR that yielded the strongest associations overall (**Fig. 3a**), with VCN being somewhat correlated and CAR MFI being less strongly correlated across all conditions (**Fig. 3b-c**). This correlation suggests that the reduction in CCR5 is less strongly correlated to the amount of CAR expressed on the surface of individual cells, and more strongly correlated with the number of cells that express CAR.

**Figure 3:**
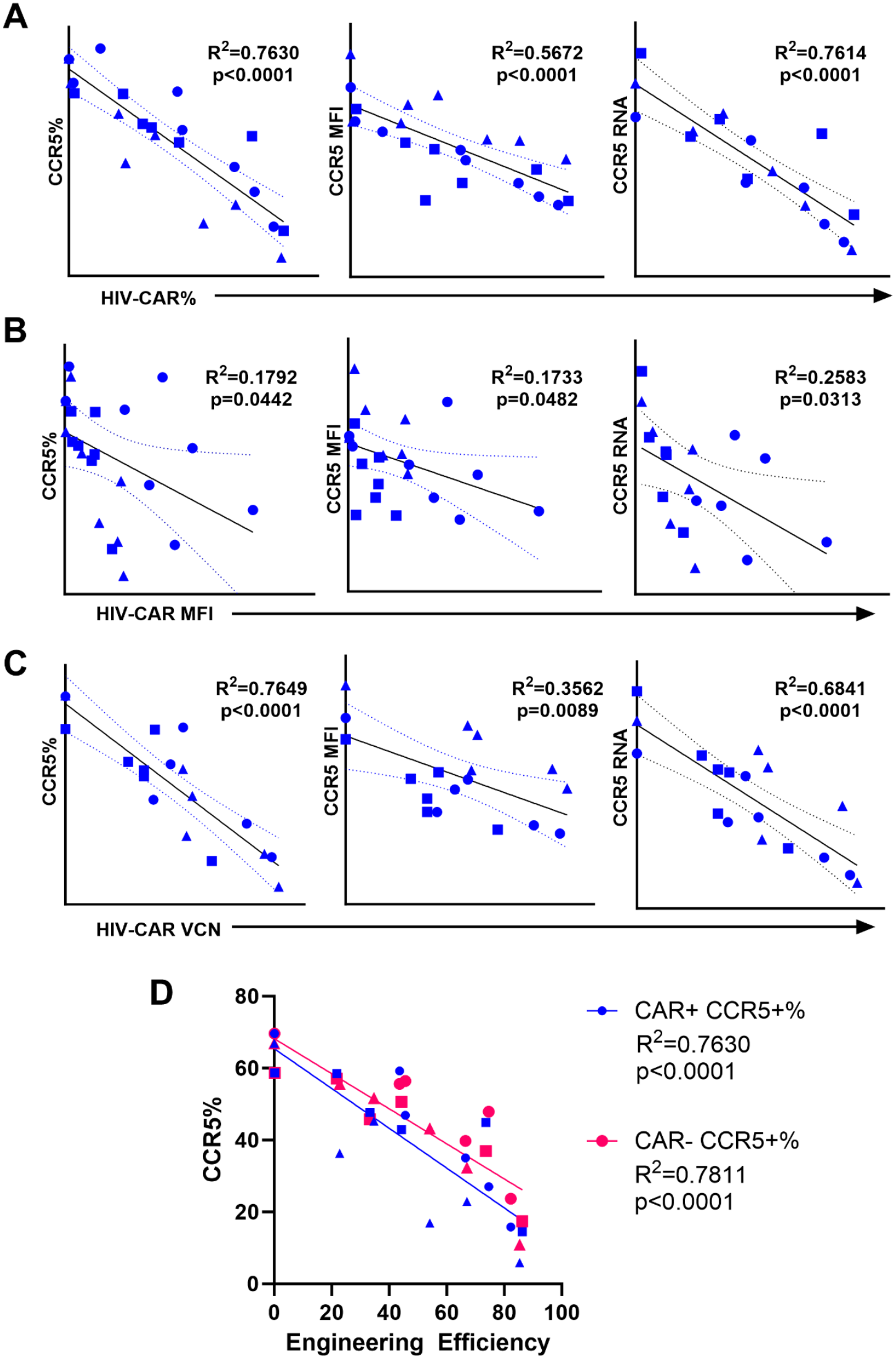
CCR5 is downregulated in CAR+ and CAR- cells. A matrix was generated graphing CCR5 % expression, MFI, and RNA levels against A) CAR%, B) MFI, and C) VCN. Only samples expressing the HIV CAR were included to compare different engineering levels of the same construct. Pearson’s correlations were run on all combinations, and R^2^ and p values are reported. D) The percentage of CCR5+ cells detected after gating through MBL(HIV-CAR)+ (blue) or MBL- (pink) populations of conditions that were transduced with the HIV-CAR construct at differing engineering efficiencies. Experiments were conducted using three human PBMC donors, each represented by a different shape.

Interestingly, in CAR engineered cell products, we also observed reductions in CCR5 expression in the non-engineered CAR negative cells. T The reductions in CCR5 in CAR- populations, also correlated with transduction efficiency (**Fig. 3d)**. These findings suggest that CAR expression leads to a reduction of CCR5 in the entire population of cells in culture regardless if a T cell is expressing CAR or not, and that the mechanism behind these changes may be due to secreted factors present in CAR culture.

### CAR expression leads to increased NF-κB activation

To identify other genes where expression is impacted by the same mechanism as CCR5, RNA-seq was performed on cells prepared for each condition to look for population-level trends. Genes were clustered based on trends in expression and then further ranked for expression pattern similarity to CCR5. 584 genes were identified which had a Pearson’s correlation greater than 0.7 compared to CCR5, therefore showing high similarity of expression pattern over the various conditions (**Fig. 4a)**. An additional 479 genes with a Pearson’s correlation value lower than -0.7 were identified, which show the exact opposing pattern of expression across conditions compared to CCR5 (i.e. upregulation in CAR engineered conditions compared to mock) **(Fig. 4a**).

**Figure 4:**
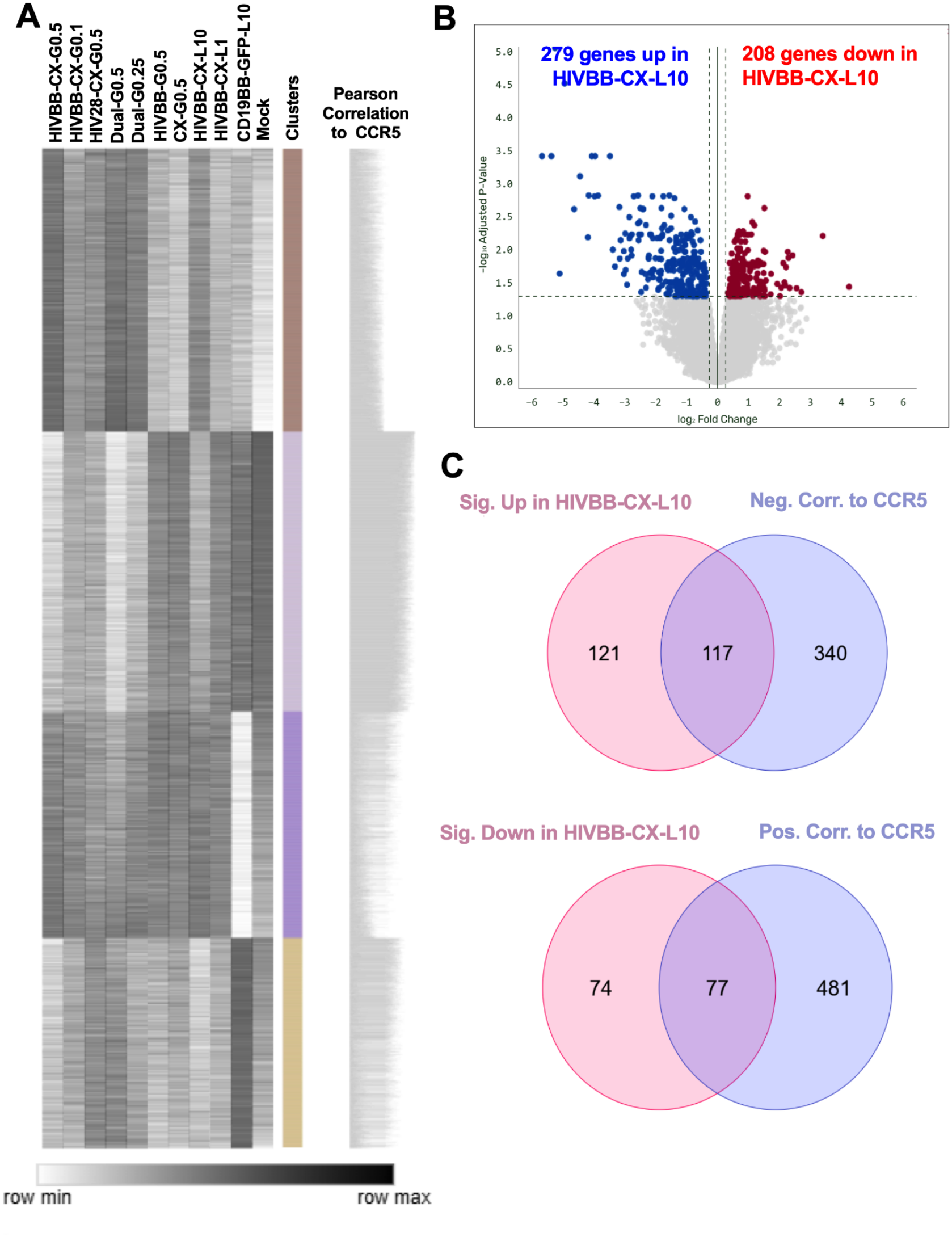
Many genes follow similar or opposite patterns of gene expression to CCR5. A) Overview of RNAseq data across all genes expressed by each condition. Four colored groups represent K-means clusters pooling genes by expression patterns across all conditions. The gray chart on the right side visualizes Pearson’s correlation of gene expression to CCR5. All data represent the mean of three human donors. B) A representative volcano plot showing genes significantly up or down regulated in HIVBB-CX-L10 engineered T cells relative to mock-engineered T cells. The threshold for significance was p<0.05, and the threshold for fold-change was >1.5. C) Venn diagrams showing the overlap of gene sets selected from panels A and B. The upper diagram compares genes with a Pearson’s correlation to CCR5 <-0.7 and genes that were significantly upregulated in HIVBB-CX-L10(>1.5 fold-change, p<0.05), and the lower diagram compares genes with a Pearson’s correlation to CCR5 >0.7 and genes that were significantly downregulated in HIVBB-CX-L10 (>1.5 fold-change, p<0.05).

To limit the dataset to the genes most impacted by CAR expression for GO pathway analysis, we identified genes that were significantly altered (>1.5 fold-change, p<0.05) in the HIVBB-CX-L10 condition compared to mock (**Fig. 4b**). This condition was chosen as a representative for comparison as it had the median transduction efficiency of the dataset. This yielded a list of 279 genes that were upregulated in HIVBB-CX-L10 and 208 genes that were downregulated. When cross-compared with the list of genes generated from correlation to CCR5, 117 genes were identified that were significantly upregulated by CAR engineering and 77 genes that were significantly downregulated **(Fig. 4c)**.

The resulting gene sets were utilized to define the molecular pathways impacted by CAR expression. Up- and down-regulated genes were each analyzed in terms of gene ontology categories and enriched biological pathways. The findings obtained from using the g:Profiler software indicated significant categories of pathway enrichment according to the gene ontology databases. The upregulated genes were significantly enriched for TNF-α factor receptor binding, canonical NF-κB signal transduction, programmed cell death, and regulation of canonical NF-κB signal transduction **(Table I)**. These upregulated molecular functions suggest strong signaling through TNFα receptors, specifically through the non-canonical TNFR2 pathway (NF-κB-mediated activation). Conversely, the downregulated genes were significantly enriched for cellular response to stimulus, regulation of response to stimulus, and Rap1 signaling (**Table I**), which is a critical controller of response to extracellular stimuli^26^. Many of these downregulated genes were extracellular signaling receptors with similar functions to CCR5.

**Table I:** Summary of gProfiler significantly enriched ontology for up- and down-regulated genes.

| **Ontology Category** | **Upregulated by CAR engineering, p<0.05 (117 genes)** | **Downregulated by CAR engineering, p<0.05 (77 genes)** |
|---|---|---|
| **GO:Molecular Function** | TNF receptor superfamily binding, TNF receptor binding | N/A |
| **GO:Biological Processes** | Intracellular signal transduction, intracellular signaling cassette, immune system process, regulation of biological process, canonical NF-κB signaling, regulation of immune processes, response to external biotic stimulus, positive biological regulation, regulation of response to stimulus, cell communication, programmed cell death, cell death, regulation of NF-κB signal transduction | Response to stimulus, immune system process, cellular response to stimulus, regulation of response to stimulus, intracellular signaling cassette |
| **GO:Cellular Component** | Cytosol, transcriptional regulator complex, costamere | Cytoskeleton, plasma membrane, actomyosin, cell periphery, cytoplasm, stress fiber, contractile actin filament bundle, centrosome, membrane |
| **Kyoto Encyclopedia of Genes and Genomes** | Apoptosis, NF-κB signaling pathway | N/A |
| **Reactome Database** | TNFR2 non-canonical NF-κB pathway | Rap1 signaling |

To further characterize the altered gene expression, gProfiler and gene set enrichment analysis (GSEA) was deployed to identify up- and down-regulated gene sets in CAR-engineered conditions compared to mock. TNFα signaling through NF-κB was within the top 4 most significantly enriched pathways for every CAR condition, and conversely was the tenth most enriched in the CXCR5 alone condition **(Table SI)**.

The results of the gProfiler and GSEA analyses indicate that significant alterations to the TNF-α pathway are occurring in CAR expressing culture conditions. We therefore looked deeper at the effect of engineering conditions on all of the genes in the canonical TNFR1 and noncanonical TNFR2 signaling pathways to confirm pathway alteration **(Fig. 5a-b)**. The TNFR1 (apoptosis) pathway components were mostly downregulated compared to mock, with the exception of FADD, Casp3, and Casp9, which were slightly upregulated in most conditions. Conversely, the TNFR2 (NF-κB-mediated activation) pathway markers showed more mixed expression, with many of the early TNF-α receptor binding proteins and nuclear transcription factors being upregulated, while some of the intermediate kinases were slightly downregulated **(Fig. 5a)**. Interestingly, NFKBIA, a gene encoding a NFKB inhibitor, is highly upregulated in engineered conditions. The combination of NFKBIA upregulation and mixed pathway up and downregulation is suggestive of heightened pathway activity, as pathway feedback mechanisms can result in either up or downregulation due to pathway usage depending on the positive or negative feedback loops in place^27^. Importantly, nearly all of the up and downregulated components are modified with increased transduction efficiency, and are either uniformly up or downregulated across all engineered conditions, although with some additional impact based on costimulatory domains. These data indicate that CAR expressing conditions have heightened NF-κB-mediated activation despite no antigen being present, which aligns with previous descriptions of tonic signaling of engineered CAR T cells^3,5,9,10,28,29^.

**Figure 5:**
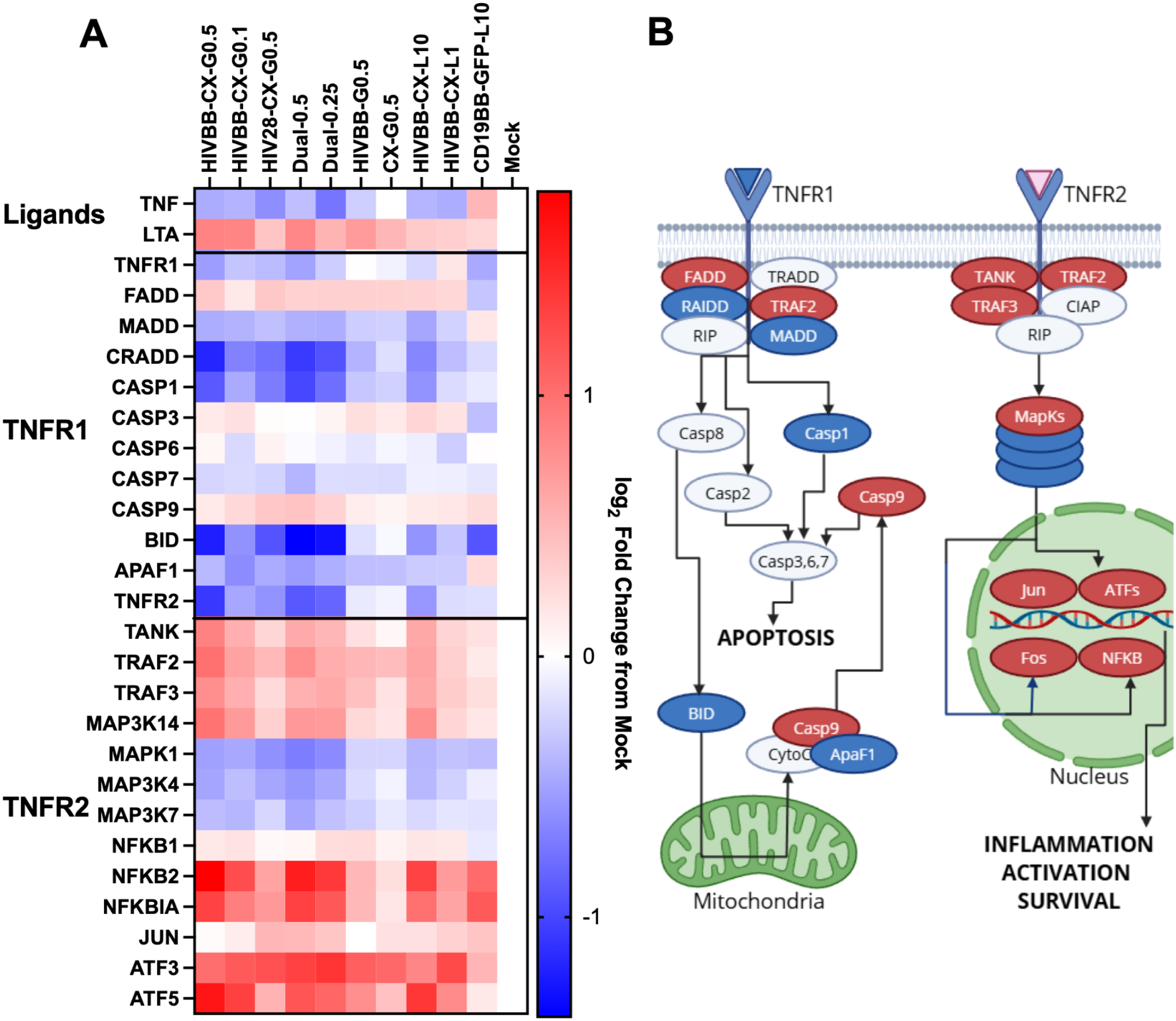
Engineered T cells showed increased activation of NF-κB signaling. A) Heat map of genes associated with the TNFR1 and 2 signaling pathways. All conditions are normalized to mock. B) Simplified map of the TNF signaling pathways for reference of the roles of each gene in the pathway. Proteins are color-coordinated to match the fold change on the left.

### CAR engineering leads to increased NF-κB-related cytokine production and decreased surface expression of cytokine receptors

Based on the finding that NF-κB signaling was heightened in CAR cells, we hypothesized that we would observe increased levels of NF-κB-induced cytokines in the supernatant of our CAR-culture conditions. This, in turn, could explain alterations in receptor expression, as high cytokine exposure can trigger feedback loops which regulate receptor expression^30,31^. To test this hypothesis, supernatant samples were taken from cells engineered with the HIV 4-1BB CAR/CXCR5 MOI 0.5 condition or mock cells at post-thaw days 1 (baseline levels before activation), 3 (two days post-activation, at time of engineering), 5,7, and 9. Nomic’s nELISA was used to determine the concentration of over 1000 soluble factors in the medium from HIV-CAR and Mock T cells, and the Boston University reference list of NF-κB target genes was used to narrow our search to cytokines directly impacted by NF-κB^32^. Different donors produced highly variable levels of cytokines, however some cytokines appeared to be elevated in CAR cells compared to mock at days 7 or 9: CCL1, CCL19, CCL23, CCL4, CCL5, CXCL6, CXCL9, IFNγ, and TNF **(Fig. 6)**, and somewhat CCL15, CCL17, CCL22, CCL3, CXCL11, IL10, and IL11, although with higher overlap in data spread **(Fig. S4)**. Interestingly, almost all of these cytokines showed the highest concentration and the highest magnitude of difference at day 7 of the manufacturing, and the difference between CAR and mock was either partially or entirely diminished by day 9.

**Figure 6:**
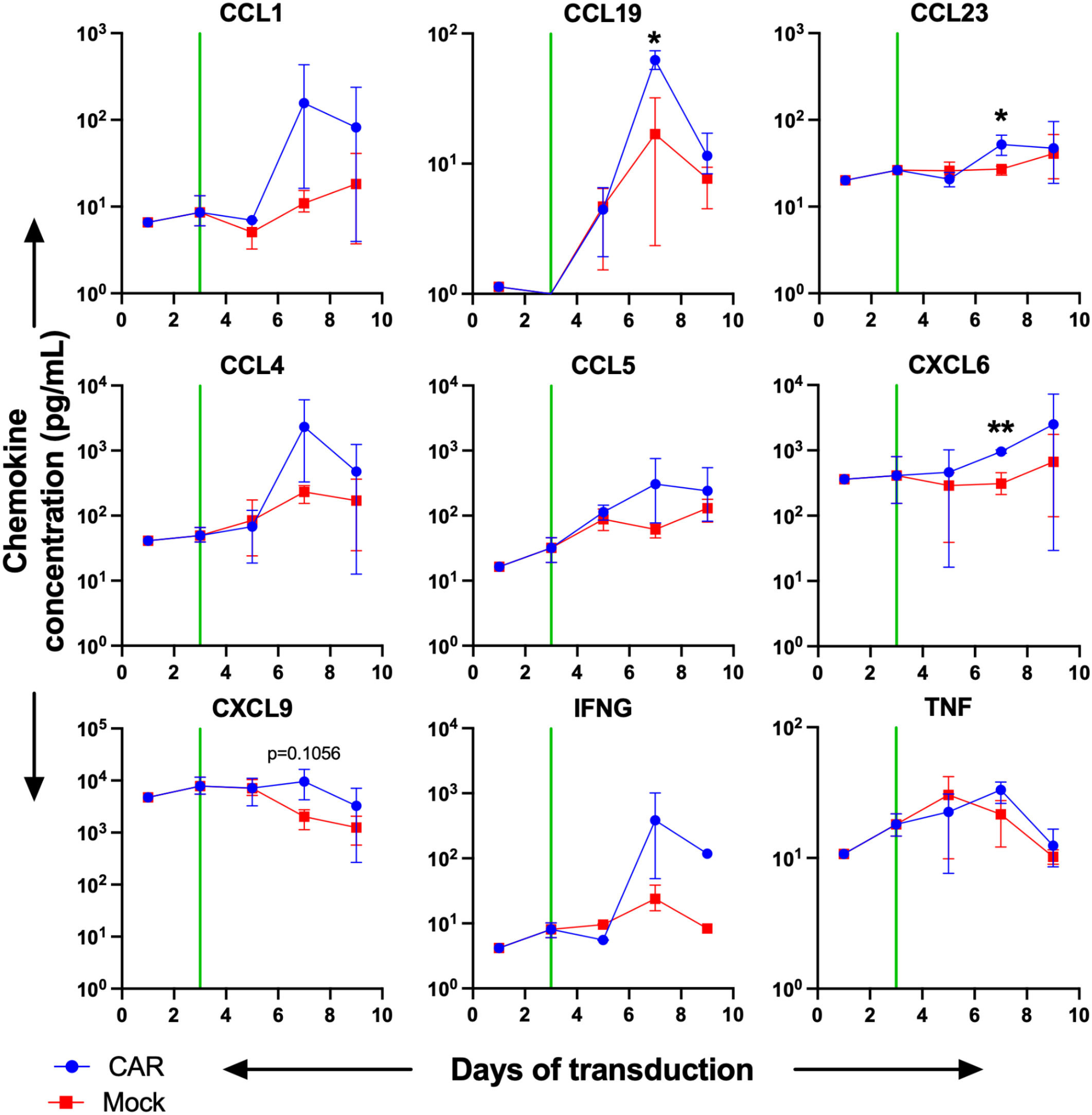
NF-κB-associated cytokines are upregulated in CAR cells. Cytokine levels in the culture medium of HIV CAR/CXCR5 or Mock T cells over time were detected by nELISA. Green lines indicate the day of transduction. Where applicable, Mann U Whitney tests were used to statistically evaluate comparisons between CAR and mock at individual time points.

If the altered expression of cytokine receptors in CAR conditions was correlated with the observed upregulation of NF-κB-associated cytokines, we would expect that the chemokine/cytokine receptors of NF-κB-associated cytokines should be altered in CAR conditions compared to mock, and that there should be a temporal relationship between the upregulation of cytokines and changes in the expression of their receptors. To test the first part of this hypothesis, we examined the expression of the paired cytokine receptors of the NF-κB-related cytokines identified and described in the previous section **( Table SII)**.

Overall, the majority of chemokine and cytokine receptors were transcriptionally downregulated in CAR conditions compared to mock **(Fig. 7a**). Specifically, ACKR2, ACKR3, CCR1, CCR10, CCR3, CCR5, CCR7, DCR2, DR5, IFNGR1, IL2RB1, IL2RB2, ILR1, ILR2, TACI, TNFR1, TNFR2 showed downregulation across all engineered conditions, while ACKR1, BAFF-R, BCMA, IFNGR2, and IL10RA were upregulated in CAR conditions. Other receptors showed mixed or no change across conditions. While not all receptors are downregulated in CAR cells, nearly all showed consistent patterns of change through all CAR conditions, following the original observed trend of CCR5 **(Fig. 7a**).

**Figure 7:**
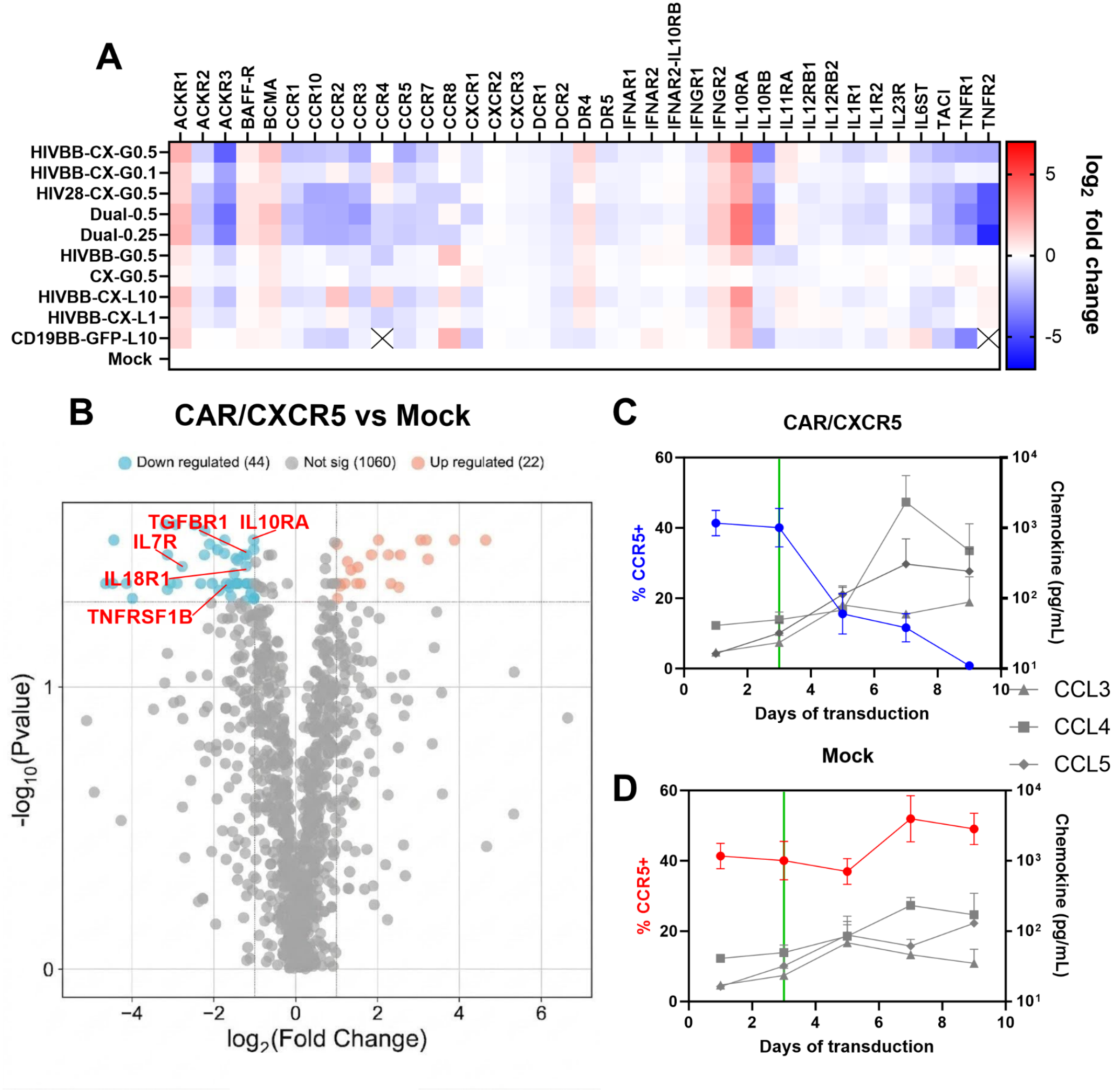
Decreasing CCR5 cell surface protein expression correlates with increases in its chemokine ligands over time. A) Heat map of chemokine/cytokine receptors cell surface protein levels. All conditions are normalized to mock and shown as log2 fold change. Xs stand in for places where no transcript of the gene was detected in that condition. B) Volcano plot showing significantly enriched surface proteins comparing HIV CAR/CXCR5 with mock T conditions. The threshold for significance was p<0.05, and the threshold for fold-change was >2. The percentage of cells expressingCCR5 detected by flow cytometry compared to its ligands (CCL3, 4, 5) detected by nELISA in the cell supernatant in C) CAR/CXCR5 (blue) or D) mock cells (red) over the course of transduction.

To determine whether these RNA level changes in receptor expression correlate with differential accumulation at the protein level, we performed surface proteomics on HIV CAR/CXCR5 gammaretrovirus MOI 0.5 engineered cells compared to mock. While some proteins were not detected in these samples, IL10RA and TNFRSF1B (TNFR2) were confirmed to be significantly downregulated (**Fig. 7b**). Additionally, surface proteomics identified downregulation of TGFBR1, IL7R, and IL18R. These three receptors are all pro-inflammatory cytokine receptors that share cross-talk pathways with NF-κB, or can even be directly downregulated by NF-κB activity, such as IL7R ^33–37^. This finding suggests two potential mechanisms may be at play, the direct modulation of receptor expression from NF-κB activity, as well as the indirect modulation through receptor feedback loops and desensitization.

Lane et al. previously showed that CCR5 was downregulated in peripheral blood lymphocytes through TNF/NF-κB-driven increased secretion of its ligands, CCL3(MIP1a), CCL4(MIP1b), and CCL5 (RANTES)^38^. To determine if a similar relationship existed in CAR engineered cells, we examined the surface protein expression of CCR5 and its three chemokine ligands (CCL3, 4, and 5) at multiple time points over the course of a transduction. In CAR/CXCR5 engineered cells, CCR5 levels began to decline between day 3 of engineering and day 5, and continued to decrease throughout the remaining days (**Fig. 7c**). Simultaneously, the levels of CCL4 and CCL5, and to a lesser extent CCL3, increased between day 3 and 5 and continued to increase or maintain high levels through the remaining days. In Mock T cells, CCR5 levels were maintained throughout the culture period, and levels of all three chemokines remained low **(Fig. 7d**). These findings support a temporal association between the increase in chemokine levels and the decrease in CCR5 expression and support the hypothesis that NFKB-directed increase in cytokines from CAR engineered cells can lead to decreased receptor expression.

### Reducing CAR tonic signaling through increased ionic concentration can restore receptor expression

Finally, to confirm that CAR tonic signaling is the mechanism of action driving the cellular changes that lead to disruptions in receptor expression, we evaluated if we could rescue the phenotype of CAR engineered cells by blocking tonic signaling activity. Chen et al previously established that charge density of CAR is the major driver of tonic signaling^3^, and showed that boosting ionic strength in the culture medium during *ex vivo* CAR-T cell expansion could minimize spontaneous CAR activation and alleviate CAR-T cell exhaustion due to tonic signaling. We therefore compared HIV-CAR/CXCR5 transduced cells in regular medium compared to medium containing 50 nM NaCl to see if blocking surface tonic signaling could rescue the phenotype of engineered cells. CAR T cells engineered in high salt and regular conditions showed comparable transduction efficiencies (**Fig. 8a**). When assessing our representative surface protein marker CCR5, we found that CCR5 levels were restored in high salt CAR conditions compared to mock by both percent expression and MFI (**Fig. 8b-c)**. Interestingly, mock-engineered T cells cultured with high salt also showed an increase in CCR5 expression compared to mock T cells in regular medium (**Fig. 8b-c**). We next performed RNA-seq on the high salt and regular CAR T cells to look at the impacts of high salt on gene expression. While 289 genes were significantly differentially expressed in CAR/CXCR5 cells cultured in normal medium compared to mock cells (**Fig. 8d**), only 7 were significantly differentially expressed in cells cultured in high salt conditions compared to mock (**Fig. 8e**). Upon examination of the expression levels of chemokine and cytokine receptors which were impacted in our previous experiments, we found that the phenotypic changes compared to mock were reduced in almost all receptors, or in a few cases reversed (**Fig. 8f**). These findings indicate that tonic signalling is the mechanism of action driving the cellular changes that lead to disruptions in receptor expression, and indicate that reducing tonic signaling through increased ionic concentration in the medium can prevent these changes.

**Figure 8:**
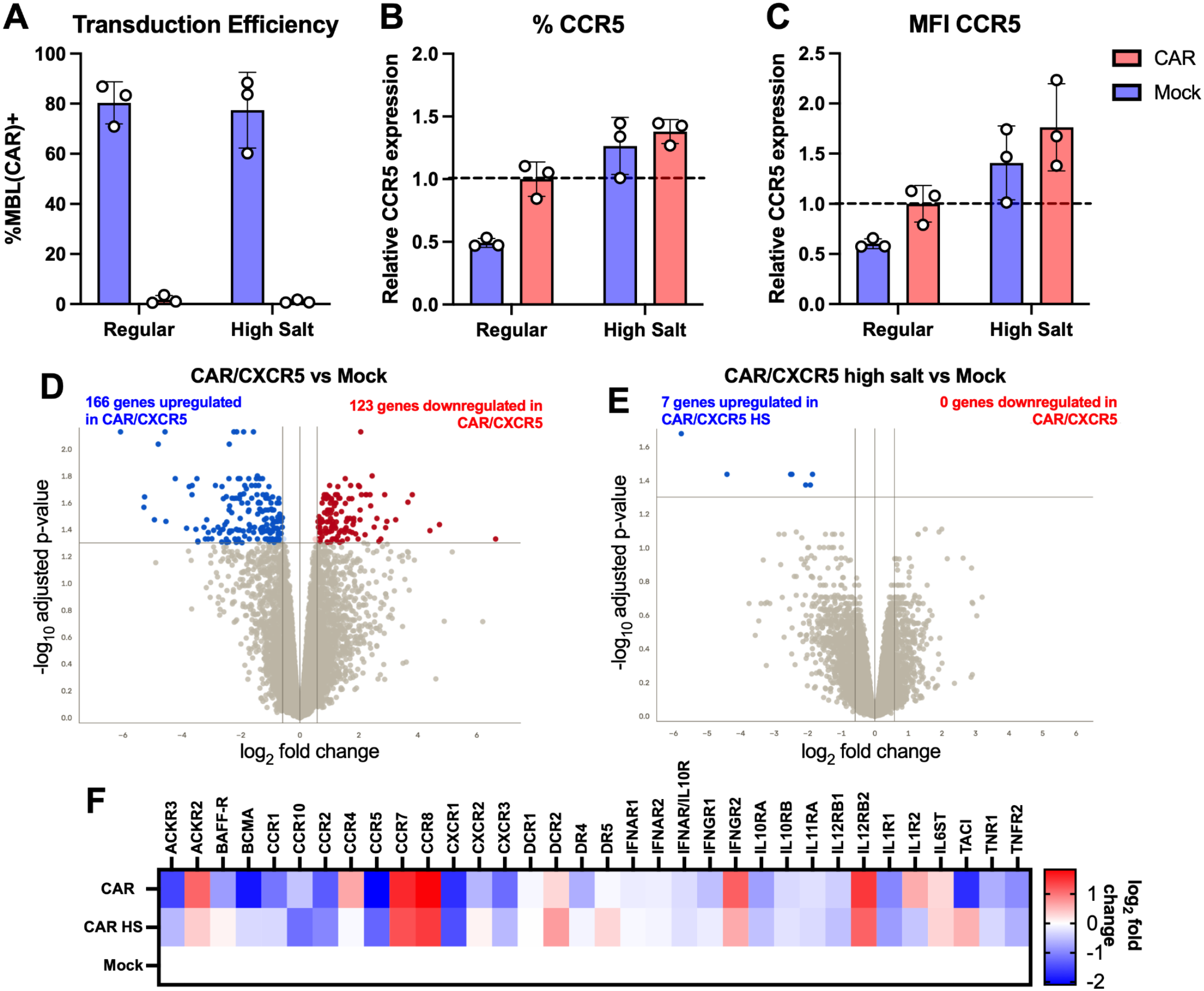
Increasing ionic concentration in culture medium reduces receptor loss on CAR T cells. A) Transduction efficiencies of HIV-CAR/CXCR5 T cells in either regular medium or medium cultured with 50 nM additional NaCl. Cells were transduced with gammaretrovirus at MOI 0.5 and compared to mock T cells. Levels of CCR5 in CAR and mock T cells in high salt and regular salt conditions, shown as B) % CCR5 expression and C) MFI of CCR5+ cells. Volcano plot showing significantly enriched genes by RNA-seq comparing the D) CAR engineered cells in normal medium condition with mock T cells and the E) CAR engineered cells in high salt (HS) medium compared to mock T cells. The threshold for significance was p<0.05, and the threshold for fold-change was >1.5. F) Heat map of chemokine/cytokine receptors by RNA-seq for CAR and CAR high salt (HS) engineering conditions compared to mock T cells. All conditions are normalized to mock and shown as log2 fold change.

## Discussion

Here, we characterize a previously underexplored aspect of CAR T cell tonic signaling and its impact on the expression of surface receptors. We observed a disruption in the expression of CCR5 linked specifically to conditions where cells were engineered with CAR, and to a lesser extent CXCR5, and the extent of downregulation directly correlated with the percentage of cells expressing CAR in the total population.

Interestingly, we found that CCR5 was downregulated across the entire population of cells in culture, not just those expressing CAR. This finding indicated that overexpression of CAR led to secretion of factors that affected chemokine receptor expression in nearby non-engineered T cells. Indeed, through RNA-seq, we uncovered that many additional cytokine and chemokine receptors were downregulated following the same patterns of expression as CCR5 across engineered conditions. These observations led to the development of a potential mechanism connecting tonic-CAR engineering to changes in receptor expression; tonic CAR engineering has been previously shown to lead to tonic signaling and activation through NF-κB, which in turn upregulates the expression of chemokines and cytokines in cells^39^, thereby increasing the level of cytokines in the surrounding medium, which can bind with their receptors on nearby cells. When high levels of ligand binding occur on these receptors, it can trigger downregulation through a desensitization mechanism that first leads to receptor internalization and, with prolonged overexposure, leads to transcriptional downregulation^40^. The role of cytokine/receptor feedback also accounts for why both CAR+ and CAR- cells in culture conditions showed equal reductions in CCR5, as CAR cells would secrete cytokines into culture, exposing all cells to increased levels of cytokines over time. These findings indicate that engineered cells with tonic CAR signalling when infused into animals and people, may lead to alterations to the immune microenvironment.

Through a combination of RNA-seq, surface proteomics, and nELISA, we found several lines of evidence to support this potential mechanism. First, NF-κB signaling was highly upregulated in CAR engineering conditions, even in the absence of antigen, aligning with previous work which suggests tonic signaling in CAR expressing cells leads to NF-κB activation^5,41^. Additionally, there was evidence of increased exhaustion and activation marker expression in CAR engineered cells compared to mock, aligning with field-defined definitions of tonic signaling^3,42,43^. Next, many NF-κB-associated cytokines were upregulated in CAR engineered conditions, and many of their respective receptors were also altered following the same trends in engineering. Taking this a step further, we assessed the expression of CCR5 over the course of our transduction protocol as well as the expression of its ligands, and found that ligand concentration was elevated following engineering with CAR, and this was correlated with the timeline for decrease in CCR5 receptor expression. Finally, reducing CAR tonic signaling through increased ionic salt concentration in culture restored the expression of chemokine receptors supporting our hypothesis that tonic signaling drives the changes in expression.

To our knowledge, this is the first report of an in-depth characterization on the changes in surface receptor expression via CAR tonic signaling. It is of particular interest that this effect of tonic signaling can impact both CAR expressing T cells and non-engineered bystander T cells in proximity due to the release of cytokines into culture. Importantly, we found that the reduction in receptor expression was present across multiple CAR types with differing costimulatory domains and antigen recognition domains. This differs from other traditionally described impacts of tonic signaling such as cell exhaustion, which vary by type of CAR and co-stimulatory domains. We had previously found evidence of tonic signaling from the 4-1BB version of the HIV-CAR construct^17^ and tonic signaling has also been described in CARs with CD28 costimulatory domains^29^, albeit with a different outcome on cell phenotype. In CARs using CD28 co-stimulation, tonic signaling is measured by prolonged expansion, constitutive cytokine release, and increased effector phenotype ^29^, however, tonic signaling in 4-1BB CAR cells is more associated with increased apoptosis. In our analysis of exhaustion and activation markers, we observed increased activation and exhaustion marker expression in CD28 CAR, aligning with previous results^9,17^, however both showed equal reduction in receptor expression. Similarly, previous studies have indicated that CD19 CAR cells have relatively low levels of tonic signaling^9,44^, and the upregulation of some NF-κB pathway components by CD19 CAR cells was somewhat lower compared to other CARs in this study, albeit still present. Despite this lower level of upregulation, CD19 CAR expression still led to reductions in chemokine receptor expression. These observations suggest that tonic signaling might be more widespread than traditionally defined by exhaustion and activation phenotype alone. Some studies have also described tonic signaling mechanisms through the CD3z domain independent of costimulatory domains^45^, and as all CARs in these experiments had fully functional CD3z domains, the finding that downregulation was observed in all CAR conditions could suggest the influence of the CD3z domain.

Despite tonic signaling being a known driver of exhaustion and cell dysregulation^9,10^, most studies involving CAR T cells have not fully considered its effects on product efficacy. When CAR-T cells are infused as therapy, they are expected to respond to normal cell stimuli in order to direct their migration and killing of target cells^46,47^, and failure to do so could result in lower therapeutic efficacy. Prolonged overexposure to cytokines in *ex vivo* culture may inadvertently hinder the normal functionality of cells through downregulation of important receptors. Future studies should explore potential mitigation strategies including identifying optimal engineering levels, culture conditions, and alternative variations on the CAR construct. Because we saw an impact of CAR engineering efficiency on receptor expression, future work could aim to identify engineering levels where maximum target specificity is balanced with minimal receptor loss. It is possible that there is an optimal level of engineering where CAR expression is sufficient to induce a cytotoxic effect while minimizing the downregulation of receptors. Additionally, optimization of culture conditions and timing should be explored to balance beneficial cytokine levels with receptor expression. Here we showed that increasing ionic salt concentration could restore receptor expression, and other additives such as dasatinib^48,49^ could be explored to block other aspects of tonic signaling. *Ex vivo* engineering could also be circumvented altogether with the fields move towards *in vivo* generation of CAR T cells with lentiviral or lipid nanoparticle technologies^50^, and the production of CAR cells in a more diffuse environment may mitigate some of these effects. Finally, future research could investigate the use of modified CAR receptors, such as 1XX CARs which have a reduced number of ITAMs to reduce signaling strength^51,52^, CARs with reduced positive charge patches in the recognition domain to reduce clustering ^3^, or CARs with drug-regulatable switches to create periods of transient rest from tonic signaling^53^. All of these methods have been shown to reduce exhaustion and dysfunction from tonic signaling in CAR T cells, and may have an impact on the observed downregulation of surface receptors as well.

It is of note that the observed increases in cytokine levels peaked in many cases at day 7 of manufacturing and was slightly reduced by day 9. This reduction could be explained by the feedback mechanisms responding to cytokine overproduction. First, cytokine levels are increased due to NF-κB signaling, and this causes receptor desensitization and subsequent downregulation, as we demonstrated. Through related negative regulatory pathways, cells also begin to decrease cytokine production in order to adjust the amount of cytokines being produced^31,54^. Several mechanisms for cytokine downregulation have been described, including through decreased transcription, mRNA degradation, and protein blockade^31,54^. It is therefore perhaps unsurprising that cytokine levels begin to decrease shortly following the receptor desensitization, as these mechanisms are both signs of cells working to combat the effects of cytokine overexposure.

Since this study was conducted entirely *in vitro* and entirely prior to antigen exposure, we can not opine on how these responses would change in response to the complex *in vivo* environment of cancer or HIV infection. It is possible that the downregulation of receptor expression could be further exacerbated *in vivo* due to the increased inflammation in the environment driving elevated levels of cytokine signaling^55,56^. Conversely, it is also possible that once infused, these cells may improve as they would no longer be in close proximity with other tonically-signaling CAR cells producing large amounts of chemokines^57^. Follow-up studies should examine transcriptomics and proteomics post-antigen exposure and use single-cell technologies to monitor how gene expression changes in CAR-expressing cells after infusion^58,59^. Engineering with additional constructs and engineering techniques should also be investigated to see if they yield similar results. It is known that viral engineering can accentuate the impacts of tonic signaling in CAR cells through positive feedback on the viral promoter^5^. However, we found preliminary evidence that transposon-engineered cells lead to similar levels of disruption in surface expression of CCR5 compared to virally transduced cells at the same construct expression level. Further study is warranted to evaluate additional engineering techniques and examine the full array of genes that are impacted by nonviral engineering.

In conclusion, we have demonstrated that tonic signaling through NF-κB due to CAR engineering leads to increased cytokine production, and subsequent alteration of cytokine receptor expression on both CAR+ and CAR- T cells in culture. The alteration of cytokine receptor expression may greatly impact the ability of CAR T cells to respond to inflammatory signaling. This work aids in the understanding of the complete range of impacts of tonic CAR signaling and will further support efforts to improve future generations of CAR-T cell therapies with enhanced efficacy and functionality.

## Materials and Methods

### Gammaretrovirus and lentivirus preparation

Gammaretrovirus (GRV) was prepared as previously described^13,16^. In brief, GRV was produced by Lipofectamine 3000 (Invitrogen)-mediated transfection of 293T cells with a pMSGV plasmid encoding the construct of interest as well as packaging plasmids RD114, Gag/Pol, and VSV-G (at ratios of 3:1:1:0.4). After 48 hours, supernatants containing the viruses were collected, flash frozen in single use aliquots and then functionally titered by flow cytometry. Lentivirus was produced by Lipofectamine 3000-mediated transfection of 293T Lenti-X cells with a pRRL plasmid encoding the construct of interest, as well as packaging plasmids Rev, Gag/Pol, and Cocal (at ratios of 3:1:1:0.4, respectively). After 48 hours, supernatant containing the virus was collected, concentrated using Amicon Ultra-15 Centrifugal Filter Devices (Millipore), flash frozen in single use aliquots, and titered as with gammaretrovirus. Lentiviral packaging plasmids and 293T Lenti-X cells were kindly provided by Dr Scott Kitchen (UCLA).

### Transposon and base editor preparation

ABE8eNG base editor plasmid was obtained from Addgene (https://www.addgene.org/138489/) and cloned into a pmRNA vector. ABE8e mRNA was produced by Trilink Biotechnologies. Nanoplasmid encoding the bispecific CD4-MBL CAR with the 4-1BB intracellular domain and CXCR5 was synthesized by Aldevron.

### Engineering of human T cells with virus, transposons, and/or base editing

PBMCs were cultured as previously described^13,14,16,17^, with the following specifications: PBMCs were isolated by density gradient centrifugation from Trimacones obtained from Innovative Blood Resources. Cells from three donors were cultured in X-vivo cell medium (Lonza) with 10% FBS and 1% PSG, and in some cases 50 nM NaCl as mentioned in the text. Cells were activated for 48 hours with anti-CD3 (NIH reagent program, OKT3) and anti-CD28 (Invitrogen, CD28.2) antibodies, and then engineered with the designated combination of virus, transposons, and base editor based on the conditions needed for each experiment. For viral engineering, 12-well suspension culture plates were coated with retronectin (10 ng/uL). On the day of engineering, virus was added to the retronectin-coated plates at an MOI of 0.5 unless otherwise specified. If they received transposon engineering or base editing, cells were electroporated using the Lonza Amaxa electroporation system with either TCBuster mRNA and CAR/CXCR5 nanoplasmid DNA or ABE8Eng and gRNA for CCR5. Virally transduced cells were plated on the virus-coated plates at a concentration of 0.75 X 10^6^ cells/well. If cells were not virally transduced, they were plated at the same density on retronectin-coated plates. After a 48 hour incubation period, cells were expanded for four days in Grex plates. All flow cytometry, assays, transcriptomics, and proteomics were performed at this time point unless otherwise specified in the text.

### RT-PCR for CCR5

Expanded CAR and control NK cells were harvested, and total RNA was isolated using the RNeasy Mini Kit (Qiagen, 74104) following the manufacturer’s instructions. 1 µg of RNA was reverse-transcribed into cDNA with the SuperScript IV RT Kit (Life Technologies, 18090050). qPCR reactions were performed using SsoAdvanced Universal SYBR® Green Supermix (Bio-Rad, 1725274) with the following primers: PD-1 forward (CCCTGGTGGTTGGTGTCGT) and reverse (GGCTCCTATTGTCCCTCGTGC); β-actin forward (AGGCACCAGGGCGTGAT) and reverse (TGGGGTACTTCAGGGTGAGGA). Amplification was carried out on a CFX96 Real-Time PCR System (Bio-Rad), and data were analyzed using CFX Manager 3.1 software (Bio-Rad, CA, USA). Relative gene expression was calculated using the comparative Ct (ΔΔCt) method with β-actin as the internal control, and the percentage reduction in expression was calculated as: % Reduction = (1−Relative Expression)×100.

### Resistance Assay

CD4+ T cells were separated from PBMCs using a MagSep column and then transduced following the procedure described above. After expansion, cells were plated with 7.2 ng of HIV_BaL_ virus per 1 X 10^6^ cells and spinoculated for two hours. Cells were cultured for 48 hours, and infection with HIV was assessed by staining for the HIV capsid protein, p24 (BEI/HIV reagent program), and analyzed by flow cytometry. Cells were gated lymphocytes, singlets, alive, CD3+, CAR+, and then p24+.

### Flow cytometry

Antibodies used in this study were as follows: CD3 (BD Pharmingen, P34.2, 557917), Live/Dead NIR (Invitrogen, L34976A), CD185 (CXCR5) (Invitrogen, MU5UBEE, 12-9185-42), MBL (Invitrogen, 3E7, custom-made and labeled with Alexa Fluor 647, Invitrogen, A20186), CCR5 (Biolegend, J418F1) and p24 (NIH-ARP, HIV1-24/661, 24-MSM1-661). Flow cytometric data were acquired on a Beckman Coulter CytoFLEX and analyzed with FlowJo software version 10 (BD Life Sciences). See **supplemental figure 3** for the gating strategy.

### Transcriptomics and Analysis

Cell samples for transcriptomics were collected on day 9 of transduction and resuspended at 1 X 10^5^ cells in 50 ul of Zymo DNA/RNA Shield™ each. RNAseq was performed by Plasmidsaurus using Illumina sequencing technology with custom analysis and annotation. Additional analysis was performed using Phantasus v1.31.1^60^, and gProfiler^61^.

### Surface Proteomics and Analysis

T cells were transduced as described above and prepared for proteomics on day 9. Cell surface proteins were enriched using the Cell Surface Protein Isolation Kit (Thermo Scientific, #A44390) according to the manufacturer’s instructions. Briefly, donor T cells were washed with PBS at room temperature and incubated with Sulfo-NHS-SS-Biotin to covalently label surface-exposed primary amines. Excess biotin was quenched and removed by washing with ice-cold TBS, followed by cell lysis in buffer supplemented with protease inhibitors (Thermo Scientific, #87786). Biotinylated proteins were captured using NeutrAvidin-conjugated agarose beads, extensively washed, and eluted under reducing conditions. Eluted proteins were digested with trypsin (Thermo Scientific, #A40006), and the resulting peptides were purified using the EasyPep Mini MS Sample Prep Kit (Thermo Scientific, #A40006) prior to LC-MS/MS analysis. Mass spectrometry data were processed using Proteome Discoverer software (Thermo Scientific), and protein identification was performed against the UniProt human database.

### nELISA

Supernatant from transduced cells or mock cells was collected on days 1, 3, 5, 7, and 9 of the transduction protocol and frozen at -80 °C. An ELISA was run by Nomic Bio using their described protocols.

### Statistics

All statistics were performed in GraphPad Prism v10.1.2, Phantasus, or gProfiler. Where appropriate, Kruskal-Wallis tests with Dunn’s multiple comparisons, linear regressions, Pearson’s correlations, K-means clustering, GSEA, and moderated t-tests (Limma) were used as indicated in the text.

## Data availability statement

All datasets underlying this article can be obtained through reasonable requests to the corresponding author.

## Acknowledgments

This work was supported by NIAID R01 (AI161017) to P.J.S. and B.S.M. We thank Jason Bell for his input on study design and analysis. We thank Dr. Priyanka Gupta and Dr. Timothy Folsom for their assistance with sample preparation for the nELISA assay. Figures were generated using Biorender, GraphPad Prism, Phantasus, InteractiVenn, and Plasmidsaurus. IL-2 (Tecin) and anti-CD3 (OKT3) were kindly provided by the BRB Preclinical Repository Reagent Program, Frederick National Laboratory for Cancer Research. We thank Dr. Scott Kitchen for the lentiviral packaging materials and cells.

## Author Contributions

L.K.T.- Conceptualization (lead), Data Curation (lead), Formal Analysis (lead), Investigation (lead), Methodology (lead), Project administration (equal), Visualization (lead), Writing-original draft (lead), Writing- review and editing (lead).

M.E.C.- Data curation (supporting), Investigation (supporting), validation (supporting), writing-review and editing (supporting).

L.W.- Data curation (supporting), Investigation (supporting), validation (supporting), writing-review and editing (supporting).

P.P.- Investigation (supporting), formal analysis (supporting), methodology (supporting), writing-review and editing (supporting).

M.S.P.- Conceptualization (supporting), methodology (supporting), project administration (equal), writing-review and editing (supporting).

D.A.L.- Funding acquisition (supporting), resources (equal), supervision (equal), writing-review and editing (supporting). P.J.S.-Conceptualization (supporting), funding acquisition (equal), resources (equal), supervision (equal), writing-review and editing (supporting).

B.S.M.-Conceptualization (supporting), funding acquisition (equal), resources (equal), supervision (equal), writing-review and editing (supporting).

## References

1. Asmamaw Dejenie, T., Tiruneh G/Medhin, M., Dessie Terefe, G., Tadele Admasu, F., Wale Tesega, W., and Chekol Abebe, E. (2022). Current updates on generations, approvals, and clinical trials of CAR T-cell therapy. Hum. Vaccin. Immunother. 18, 2114254.

2. Garcia-Robledo, J.E., Cabrera-Salcedo, S., Brandauer, A.M., Romano, F., Rengifo-Martinez, J., Toro-Pedroza, A., Victoria, J.S., Rios-Serna, L.J., Loukanov, A., Cardona, A.F., et al. (2025). Engineering the next generation of CAR T-cells: precision modifications, logic gates and universal strategies to overcome exhaustion and tumor resistance. Front. Oncol. 15, 1698442.

3. Chen, J., Qiu, S., Li, W., Wang, K., Zhang, Y., Yang, H., Liu, B., Li, G., Li, L., Chen, M., et al. (2023). Tuning charge density of chimeric antigen receptor optimizes tonic signaling and CAR-T cell fitness. Cell Res. 33, 341–354.

4. Bartleson, J.M., Viehmann Milam, A.A., Donermeyer, D.L., Horvath, S., Xia, Y., Egawa, T., and Allen, P.M. (2020). Strength of tonic T cell receptor signaling instructs T follicular helper cell-fate decisions. Nat Immunol 21, 1384–1396.

5. Gomes-Silva, D., Mukherjee, M., Srinivasan, M., Krenciute, G., Dakhova, O., Zheng, Y., Cabral, J.M.S., Rooney, C.M., Orange, J.S., Brenner, M.K., et al. (2017). Tonic 4-1BB costimulation in chimeric antigen receptors impedes T cell survival and is vector-dependent. Cell Rep. 21, 17–26.

6. Khan, M.H., and Melenhorst, J.J. (2023). Positively charged patches: tonic for CAR fitness. Cell Res. 33, 331–332.

7. Calderon, H., Mamonkin, M., and Guedan, S. (2020). Analysis of CAR-mediated tonic signaling. Methods Mol. Biol. 2086, 223–236.

8. Fraietta, J.A., Lacey, S.F., Orlando, E.J., Pruteanu-Malinici, I., Gohil, M., Lundh, S., Boesteanu, A.C., Wang, Y., O’Connor, R.S., Hwang, W.-T., et al. (2018). Determinants of response and resistance to CD19 chimeric antigen receptor (CAR) T cell therapy of chronic lymphocytic leukemia. Nat Med 24, 563–571.

9. Long, A.H., Haso, W.M., Shern, J.F., Wanhainen, K.M., Murgai, M., Ingaramo, M., Smith, J.P., Walker, A.J., Kohler, M.E., Venkateshwara, V.R., et al. (2015). 4-1BB costimulation ameliorates T cell exhaustion induced by tonic signaling of chimeric antigen receptors. Nat. Med. 21, 581–590.

10. Lynn, R.C., Weber, E.W., Sotillo, E., Gennert, D., Xu, P., Good, Z., Anbunathan, H., Lattin, J., Jones, R., Tieu, V., et al. (2019). c-Jun overexpression in CAR T cells induces exhaustion resistance. Nature 576, 293–300.

11. Thron, L.K., Pumtang-On, P., Chang, J.W., Cantor, M.E., Gorrell-Brown, I., Becklin, K.L., Quinn, Z.E., Karim, A.F., Rendahl, A.K., Pampusch, M.S., et al. (2025). NK cell immunotherapy administered at the time of HIV recrudescence is associated with viral control. bioRxivorg. 10.1101/2025.11.19.688897.

12. Haran, K.P., Hajduczki, A., Pampusch, M.S., Mwakalundwa, G., Vargas-Inchaustegui, D.A., Rakasz, E.G., Connick, E., Berger, E.A., and Skinner, P.J. (2018). Simian immunodeficiency virus (SIV)-specific chimeric antigen receptor-T cells engineered to target B cell follicles and suppress SIV replication. Front. Immunol. 9, 492.

13. Pampusch, M.S., Hajduczki, A., Mwakalundwa, G., Connick, E., Berger, E.A., and Skinner, P.J. (2022). Production and characterization of SIV-specific CAR/CXCR5 T cells. Methods Mol. Biol. 2421, 171–185.

14. Pampusch, M.S., Abdelaal, H.M., Cartwright, E.K., Molden, J.S., Davey, B.C., Sauve, J.D., Sevcik, E.N., Rendahl, A.K., Rakasz, E.G., Connick, E., et al. (2022). CAR/CXCR5-T cell immunotherapy is safe and potentially efficacious in promoting sustained remission of SIV infection. PLoS Pathog. 18, e1009831.

15. Pumtang-On, P., Thron, L.K., Goodarzi, N., Davey, B.C., Sevcik, E.N., Coleman-Fuller, N., Karim, A.F., Vezys, V., Rao, M., Moriarity, B.S., et al. (2025). Humanized DRAGA mice are a valuable model to study novel immunotherapies for HIV-1. J. Immunol., vkaf185.

16. Pampusch, M.S., Haran, K.P., Hart, G.T., Rakasz, E.G., Rendahl, A.K., Berger, E.A., Connick, E., and Skinner, P.J. (2020). Rapid Transduction and Expansion of Transduced T Cells with Maintenance of Central Memory Populations. Mol Ther Methods Clin Dev 16, 1–10.

17. Cartwright, E.K., Pampusch, M.S., Rendahl, A.K., Berger, E.A., Coleman-Fuller, N., and Skinner, P.J. (2022). HIV-Specific CAR T Cells with CD28 or 4-1BB Signaling Domains Are Phenotypically and Functionally Distinct and Effective at Suppressing HIV and Simian Immunodeficiency Virus. Immunohorizons 6, 693–704.

18. Pampusch, M.S., Sevcik, E.N., Quinn, Z.E., Davey, B.C., Berg, J.M., Gorrell-Brown, I., Abdelaal, H.M., Rakasz, E.G., Rendahl, A., and Skinner, P.J. (2023). Assessment of anti-CD20 antibody pre-treatment for augmentation of CAR-T cell therapy in SIV-infected rhesus macaques. Front. Immunol. 14, 1101446.

19. Ghanem, M.H., Bolivar-Wagers, S., Dey, B., Hajduczki, A., Vargas-Inchaustegui, D.A., Danielson, D.T., Bundoc, V., Liu, L., and Berger, E.A. (2018). Bispecific chimeric antigen receptors targeting the CD4 binding site and high-mannose Glycans of gp120 optimized for anti-human immunodeficiency virus potency and breadth with minimal immunogenicity. Cytotherapy 20, 407–419.

20. Rothemejer, F.H., Lauritsen, N.P., Juhl, A.K., Schleimann, M.H., König, S., Søgaard, O.S., Bak, R.O., and Tolstrup, M. (2023). Development of HIV-resistant CAR T cells by CRISPR/Cas-mediated CAR integration into the CCR5 locus. Viruses 15, 202.

21. Sommermeyer, D., Hudecek, M., Kosasih, P.L., Gogishvili, T., Maloney, D.G., Turtle, C.J., and Riddell, S.R. (2016). Chimeric antigen receptor-modified T cells derived from defined CD8+ and CD4+ subsets confer superior antitumor reactivity in vivo. Leukemia 30, 492–500.

22. Feist, W.N., Luna, S.E., Ben-Efraim, K., Filsinger Interrante, M.V., Amorin, A., Johnston, N.M., Bruun, T.U.J., Utz, A., Ghanim, H.Y., Lesch, B.J., et al. (2025). Multilayered HIV-1 resistance in HSPCs through CCR5 Knockout and B cell secretion of HIV-inhibiting antibodies. Nat. Commun. 16, 3103.

23. Cannon, P., and June, C. (2011). Chemokine receptor 5 knockout strategies. Curr. Opin. HIV AIDS 6, 74–79.

24. Lopalco, L. (2010). CCR5: From natural resistance to a new anti-HIV strategy. Viruses 2, 574–600.

25. Hale, M., Mesojednik, T., Romano Ibarra, G.S., Sahni, J., Bernard, A., Sommer, K., Scharenberg, A.M., Rawlings, D.J., and Wagner, T.A. (2017). Engineering HIV-resistant, anti-HIV chimeric antigen receptor T cells. Mol. Ther. 25, 570–579.

26. Bos, J.L., de Rooij, J., and Reedquist, K.A. (2001). Rap1 signalling: adhering to new models. Nat. Rev. Mol. Cell Biol. 2, 369–377.

27. Asgari, D., and Tate, A.T. (2025). Positioning of negative feedback loops within immune signaling pathways influences gene expression noise. bioRxivorg. 10.1101/2024.02.22.581613.

28. Roose, J.P., Diehn, M., Tomlinson, M.G., Lin, J., Alizadeh, A.A., Botstein, D., Brown, P.O., and Weiss, A. (2003). T cell receptor-independent basal signaling via Erk and Abl kinases suppresses RAG gene expression. PLoS Biol 1, E53.

29. Frigault, M.J., Lee, J., Basil, M.C., Carpenito, C., Motohashi, S., Scholler, J., Kawalekar, O.U., Guedan, S., McGettigan, S.E., Posey, A.D., Jr, et al. (2015). Identification of chimeric antigen receptors that mediate constitutive or inducible proliferation of T cells. Cancer Immunol. Res. 3, 356–367.

30. Newton, R., Shah, S., Altonsy, M.O., and Gerber, A.N. (2017). Glucocorticoid and cytokine crosstalk: Feedback, feedforward, and co-regulatory interactions determine repression or resistance. J. Biol. Chem. 292, 7163–7172.

31. Yoshimura, A., Ito, M., Chikuma, S., Akanuma, T., and Nakatsukasa, H. (2018). Negative Regulation of Cytokine Signaling in Immunity. Cold Spring Harb Perspect Biol 10. 10.1101/cshperspect.a028571.

32. NF-kB Target Genes https://www.bu.edu/nf-kb/gene-resources/target-genes/.

33. Freudlsperger, C., Bian, Y., Contag Wise, S., Burnett, J., Coupar, J., Yang, X., Chen, Z., and Van Waes, C. (2013). TGF-β and NF-κB signal pathway cross-talk is mediated through TAK1 and SMAD7 in a subset of head and neck cancers. Oncogene 32, 1549–1559.

34. Hogan, K.A., Ravindran, A., Podolsky, M.A., and Glick, A.B. (2013). The TGFβ1 pathway is required for NFκB dependent gene expression in mouse keratinocytes. Cytokine 64, 652–659.

35. Su, C.-M., Wang, L., and Yoo, D. (2021). Activation of NF-κB and induction of proinflammatory cytokine expressions mediated by ORF7a protein of SARS-CoV-2. Sci. Rep. 11, 13464.

36. Janho Dit Hreich, S., Hofman, P., and Vouret-Craviari, V. (2023). The role of IL-18 in P2RX7-mediated antitumor immunity. Int. J. Mol. Sci. 24, 9235.

37. Ihim, S.A., Abubakar, S.D., Zian, Z., Sasaki, T., Saffarioun, M., Maleknia, S., and Azizi, G. (2022). Interleukin-18 cytokine in immunity, inflammation, and autoimmunity: Biological role in induction, regulation, and treatment. Front. Immunol. 13, 919973.

38. Lane, B.R., Markovitz, D.M., Woodford, N.L., Rochford, R., Strieter, R.M., and Coffey, M.J. (1999). TNF-alpha inhibits HIV-1 replication in peripheral blood monocytes and alveolar macrophages by inducing the production of RANTES and decreasing C-C chemokine receptor 5 (CCR5) expression. J. Immunol. 163, 3653–3661.

39. Liu, T., Zhang, L., Joo, D., and Sun, S.-C. (2017). NF-κB signaling in inflammation. Signal Transduct. Target. Ther. 2, 17023.

40. Rajagopal, S., and Shenoy, S.K. (2018). GPCR desensitization: Acute and prolonged phases. Cell. Signal. 41, 9–16.

41. Smirnov, S., Mateikovich, P., Samochernykh, K., and Shlyakhto, E. (2024). Recent advances on CAR-T signaling pave the way for prolonged persistence and new modalities in clinic. Front. Immunol. 15, 1335424.

42. Lamarche, C., Ward-Hartstonge, K., Mi, T., Lin, D.T.S., Huang, Q., Brown, A., Edwards, K., Novakovsky, G.E., Qi, C.N., Kobor, M.S., et al. (2023). Tonic-signaling chimeric antigen receptors drive human regulatory T cell exhaustion. Proc. Natl. Acad. Sci. U. S. A. 120, e2219086120.

43. Scarfò, I., and Maus, M.V. (2020). Unraveling the signaling balance of activation and exhaustion of CAR T cells. Cancer Cell 37, 143–144.

44. Landoni, E., Fucá, G., Wang, J., Chirasani, V.R., Yao, Z., Dukhovlinova, E., Ferrone, S., Savoldo, B., Hong, L.K., Shou, P., et al. (2021). Modifications to the framework regions eliminate chimeric antigen receptor tonic signaling. Cancer Immunol. Res. 9, 441–453.

45. Ajina, A., and Maher, J. (2018). Strategies to address chimeric antigen receptor tonic signaling. Mol. Cancer Ther. 17, 1795–1815.

46. Zhu, X., Li, Q., and Zhu, X. (2022). Mechanisms of CAR T cell exhaustion and current counteraction strategies. Front. Cell Dev. Biol. 10, 1034257.

47. Titov, A., Kaminskiy, Y., Ganeeva, I., Zmievskaya, E., Valiullina, A., Rakhmatullina, A., Petukhov, A., Miftakhova, R., Rizvanov, A., and Bulatov, E. (2022). Knowns and unknowns about CAR-T cell dysfunction. Cancers (Basel) 14, 1078.

48. Liang, G., Hu, P., Tran, N., Steimle, B., Carter, A., and Orentas, R. (2025). Dasatinib enhances potency of a novel CD123 CAR against AML by improving cell fitness. Blood 146, 2326–2326.

49. Rosselle, L., Leray, T., Joaquina, S., Caulier, B., McCormack, E., Gelebart, P., Wälchli, S., and Inderberg, E.M. (2025). Protocol for production of tonic CAR T cells with dasatinib. STAR Protoc. 6, 103529.

50. Huo, T., Yao, H., and Kong, Z. (2026). In vivo CAR T-cell generation: delivery platforms, clinical progress, and translational barriers. Front. Immunol. 17, 1927594.

51. Park, J.H., Palomba, M.L., Perica, K., Devlin, S.M., Shah, G., Dahi, P.B., Lin, R.J., Salles, G., Scordo, M., Nath, K., et al. (2025). Results From First-in-Human Phase I Study of a Novel CD19-1XX Chimeric Antigen Receptor With Calibrated Signaling in Large B-Cell Lymphoma. J Clin Oncol 43, 2418–2428.

52. Park, J., Lia Palomba, M., Perica, K., Devlin, S., Shah, G., Dahi, P., Lin, R., Salles, G., Scordo, M., Nath, K., et al. (2024). Calibrated CAR Signaling Enables Low-Dose Therapy in Large B-Cell Lymphoma. Res Sq. 10.21203/rs.3.rs-4619285/v1.

53. Weber, E.W., Parker, K.R., Sotillo, E., Lynn, R.C., Anbunathan, H., Lattin, J., Good, Z., Belk, J.A., Daniel, B., Klysz, D., et al. (2021). Transient rest restores functionality in exhausted CAR-T cells through epigenetic remodeling. Science 372, eaba1786.

54. Yoshimura, A., Mori, H., Ohishi, M., Aki, D., and Hanada, T. (2003). Negative regulation of cytokine signaling influences inflammation. Curr Opin Immunol 15, 704–708.

55. Wang, X., Peticone, C., Kotsopoulou, E., Göttgens, B., and Calero-Nieto, F.J. (2021). Single-cell transcriptome analysis of CAR T-cell products reveals subpopulations, stimulation, and exhaustion signatures. Oncoimmunology 10, 1866287.

56. Benmebarek, M.-R., Karches, C.H., Cadilha, B.L., Lesch, S., Endres, S., and Kobold, S. (2019). Killing mechanisms of chimeric antigen receptor (CAR) T cells. Int. J. Mol. Sci. 20, E1283.

57. Cytokines: Valuable Players in CAR-T Immunotherapy https://www.sinobiological.com/resource/featured-review/car-t-cytokine-strengthen-antitumor.

58. Rezvan, A., Romain, G., Fathi, M., Heeke, D., Martinez-Paniagua, M., An, X., Bandey, I.N., Montalvo, M.J., Adolacion, J.R.T., Saeedi, A., et al. (2024). Identification of a clinically efficacious CAR T cell subset in diffuse large B cell lymphoma by dynamic multidimensional single-cell profiling. Nat. Cancer 5, 1010–1023.

59. Sheih, A., Voillet, V., Hanafi, L.-A., DeBerg, H.A., Yajima, M., Hawkins, R., Gersuk, V., Riddell, S.R., Maloney, D.G., Wohlfahrt, M.E., et al. (2020). Clonal kinetics and single-cell transcriptional profiling of CAR-T cells in patients undergoing CD19 CAR-T immunotherapy. Nat. Commun. 11, 219.

60. Kleverov, M., Zenkova, D., Kamenev, V., Sablina, M., Artyomov, M.N., and Sergushichev, A.A. (2024). Phantasus, a web application for visual and interactive gene expression analysis. Elife 13, e85722.

61. Kolberg, L., Raudvere, U., Kuzmin, I., Adler, P., Vilo, J., and Peterson, H. (2023). g:Profiler-interoperable web service for functional enrichment analysis and gene identifier mapping (2023 update). Nucleic Acids Res. 51, W207–W212.

62. Döring, Y., van der Vorst, E.P.C., Yan, Y., Neideck, C., Blanchet, X., Jansen, Y., Kemmerich, M., Bayasgalan, S., Peters, L.J.F., Hristov, M., et al. (2024). Identification of a non-canonical chemokine-receptor pathway suppressing regulatory T cells to drive atherosclerosis. Nat. Cardiovasc. Res. 3, 221–242.

63. Garlisi, C.G., Xiao, H., Tian, F., Hedrick, J.A., Billah, M.M., Egan, R.W., and Umland, S.P. (1999). The assignment of chemokine-chemokine receptor pairs: TARC and MIP-1 beta are not ligands for human CC-chemokine receptor 8. Eur. J. Immunol. 29, 3210–3215.

64. Guan, E., Wang, J., Roderiquez, G., and Norcross, M.A. (2002). Natural truncation of the chemokine MIP-1 beta/CCL4 affects receptor specificity but not anti-HIV-1 activity. J. Biol. Chem. 277, 32348–32352.

65. Cocchi, F., DeVico, A.L., Garzino-Demo, A., Arya, S.K., Gallo, R.C., and Lusso, P. (1995). Identification of RANTES, MIP-1 alpha, and MIP-1 beta as the major HIV-suppressive factors produced by CD8+ T cells. Science 270, 1811–1815.

66. Korbecki, J., Gąssowska-Dobrowolska, M., Wójcik, J., Szatkowska, I., Barczak, K., Chlubek, M., and Baranowska-Bosiacka, I. (2022). The importance of CXCL1 in physiology and noncancerous diseases of bone, bone marrow, muscle and the nervous system. Int. J. Mol. Sci. 23, 4205.

67. Szpakowska, M., D’Uonnolo, G., Luís, R., Alonso Bartolomé, A., Thelen, M., Legler, D.F., and Chevigné, A. (2023). New pairings and deorphanization among the atypical chemokine receptor family - physiological and clinical relevance. Front. Immunol. 14, 1133394.

68. Chevigné, A., Janji, B., Meyrath, M., Reynders, N., D’Uonnolo, G., Uchański, T., Xiao, M., Berchem, G., Ollert, M., Kwon, Y.-J., et al. (2021). CXCL10 is an agonist of the CC family chemokine scavenger receptor ACKR2/D6. Cancers (Basel) 13, 1054.

69. Puchert, M., Koch, C., Zieger, K., and Engele, J. (2021). Identification of CXCL11 as part of chemokine network controlling skeletal muscle development. Cell Tissue Res. 384, 499–511.

