## Supplemental Information for "Tonic signaling in CAR T cells drives NF-κB-dependent downregulation of cytokine receptors"

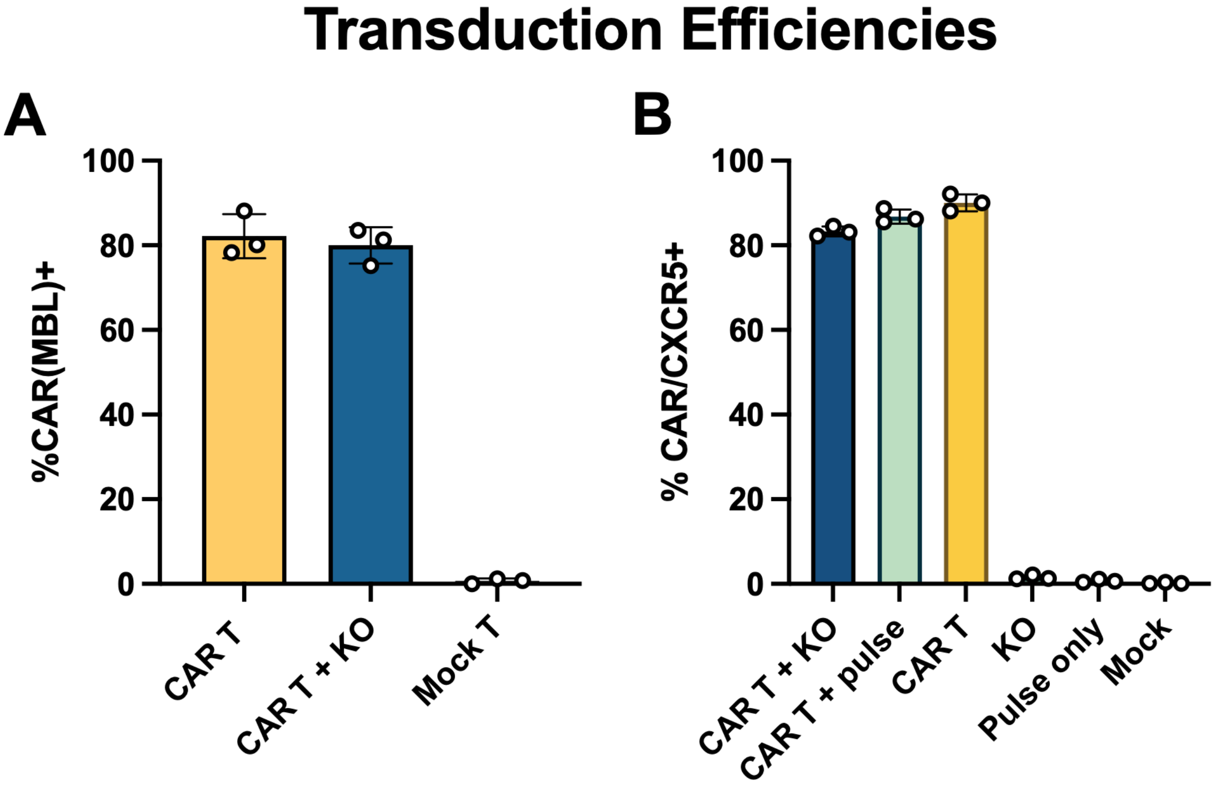


**Fig. S1: Transduction efficiencies corresponding with Figure 1.** The percentage of CAR+/CXCR5+ cells in each condition measured by flow cytometry. Graphs correspond with A) Fig.1c-e, and B) Fig. 1f. Cells were pregated lymphocytes, singlets, alive, CD3+.

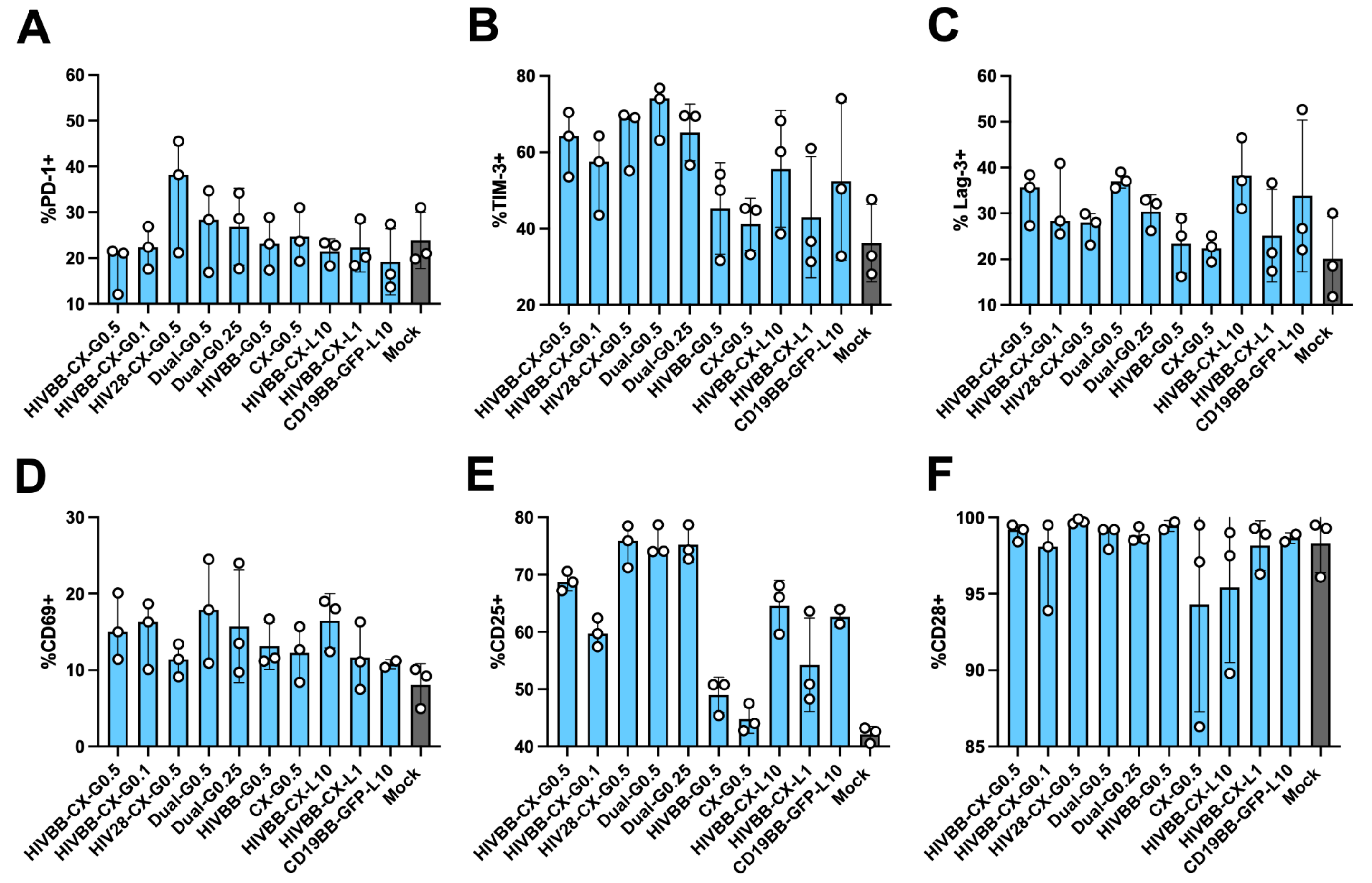


**Fig. S2: Activation and exhaustion marker expression of engineered cells.** Percent expression of exhaustion markers: A) PD-1, B) TIM-3, and C) Lag-3 across engineering conditions. Percent expression of activation markers: D) CD69, E) CD25, and F) CD28 across engineered conditions. All measurements detected by flow cytometry in three donors, mean and standard deviation shown.

**Table SI: Results of GSEA analysis on CAR-engineered cells compared to mock.** Gene sets are listed in order of q-value, lowest to highest. Only gene sets with q-value<0.05 are listed. Black gene sets are upregulated compared to mock, red are downregulated.

| Condition | Significantly enriched gene sets |
|---|---|
| **H41CG0.5** | MYC Targets V2, MYC Targets V1, TNFA Signaling VIA NF-κB, Cholesterol, Homeostasis, E2F Targets, Interferon Gamma Response, Interferon Alpha Response, G2M Checkpoint, Inflammatory Response, Protein Secretion, Estrogen Response Early, Myogenesis, Unfolded Protein Response, Hedgehog Signaling, MTORC1 Signaling |
| **H41CG0.1** | MYC Targets V2, TNFA Signaling VIA NF-κB, MYC Targets V1, Cholesterol, Homeostasis, Interferon Gamma Response, Inflammatory Response, Protein Secretion, Heme Metabolism, Unfolded Protein Response, Mitotic Spindle, IL2 STAT5 Signaling, Estrogen Response Early, MTORC1 Signaling, Hedgehog Signaling, E2F Targets, Hypoxia |
| **H28CG0.5** | MYC Targets V2, MYC Targets V1, Unfolded Protein Response, TNFA Signaling VIA NF-κB, E2F Targets, Cholesterol Homeostasis, Hypoxia, Inflammatory Response, Spermatogenesis, KRAS Signaling UP, Heme Metabolism, G2M Checkpoint, Protein Secretion, Allograft Rejection, IL2 STAT5 Signaling, Estrogen Response Early |
| **H41CG0.5 + H28G0.5** | MYC Targets V2, MYC Targets V1, TNFA Signaling VIA NF-κB, E2F Targets, Cholesterol Homeostasis, Protein Secretion, Unfolded Protein Response, Inflammatory Response, UV Response UP, G2M Checkpoint, Hypoxia, Estrogen Response Early, Interferon Gamma Response, Notch Signaling, Interferon Alpha Response |
| **H41CG0.25 + H28G0.25** | MYC Targets V1, TNFA Signaling VIA NF-κB, MYC Targets V2, Cholesterol Homeostasis, E2F Targets, Protein Secretion, Interferon Alpha Response, Inflammatory Response, Interferon Gamma Response, Estrogen Response Early, Unfolded Protein Response, G2M Checkpoint, KRAS Signaling UP, IL2 STAT5 Signaling |
| **CG0.5** | MYC Targets V2, MYC Targets V1, Unfolded Protein Response, Heme Metabolism, Protein Secretion, Mitotic Spindle, Hypoxia, E2F Targets, IL2 STAT5 Signaling, Oxidative Phosphorylation, TNFA Signaling VIA NF-κB, MTORC1 Signaling |
| **H41CL10** | MYC Targets V1, MYC Targets V2, Cholesterol Homeostasis, TNFA Signaling VIA NF-κB, MTORC1 Signaling, Oxidative Phosphorylation, E2F Targets, Unfolded Protein Response, Interferon Gamma Response, Inflammatory Response, G2M Checkpoint, Fatty Acid Metabolism, UV Response UP |
| **H41CL1** | Cholesterol Homeostasis, TNFA Signaling VIA NF-κB, MYC Targets V2, Inflammatory Response, Interferon Gamma Response, MYC Targets V1, Mitotic Spindle, Apoptosis, Unfolded Protein Response, Oxidative Phosphorylation, Interferon Alpha Response, Protein Secretion, IL2 STAT5 Signaling |
| **CD19GFPL10** | MYC Targets V1, TNFA Signaling VIA NF-κB, Epithelial-Mesenchymal Transition, Hypoxia, G2M Checkpoint, E2F Targets, Allograft Rejection, Myogenesis, Mitotic Spindle, Oxidative Phosphorylation, P53 Pathway, Androgen Response |
| **H41G0.5** | MYC Targets V2, MYC Targets V1, Interferon Gamma Response, Unfolded Protein Response, TNFA Signaling VIA NF-κB, Cholesterol Homeostasis, Inflammatory Response, Interferon Alpha Response, Mitotic Spindle, Heme Metabolism, IL2 STAT5, Signaling, Estrogen Response Late, MTORC1 Signaling, Protein Secretion, Hypoxia, E2F Targets, Apoptosis, Estrogen Response Early, UV Response UP |

**Table SII: TNF-cytokine/receptor pairings.** Unknown values were outside of the range of detection for nELISA.

*non-canonical pairing that has been described in the literature.

| Cytokine | Cytokine upregulated in CAR cells? (nELISA) | Receptor(s) |
| --- | --- | --- |
| CCL1 | Y | CCR8 |
| CCL15 | Y | CCR1, CCR3 |
| CCL17 | Y | CCR4, CCR8*[62] |
| CCL19 | Y | CCR7 |
| CCL2 | unknown | CCR2 |
| CCL20 | N | CCR6 |
| CCL22 | Y | CCR4 |
| CCL23 | Y | CCR1 |
| CCL28 | N | CCR3, CCR10 |
| CCL3 | Y | CCR1, CCR4, CCR5 |
| CCL4 | Y | CCR5, CCR1*, CCR2B*[63–65] |
| CCL5 | Y | CCR1, CCR3, CCR4, CCR5 |
| CXCL1 | unknown | CXCR2, CXCR1*, ACKR1*[66,67] |
| CXCL10 | unknown | CXCR3A, CXCR3B, ACKR2/D6*[68] |
| CXCL11 | Y | CXCR3, ACKR3*[69] |
| CXCL3 | unknown | CXCR2, ACKR1 |
| CXCL5 | unknown | CXCR2 |
| CXCL6 | Y | CXCR1, CXCR2 |
| CXCL9 | Y | CXCR3 |
| IFNB1 | N | IFNAR (IFNAR1 + IFNAR2) |
| IFNG | Y | IFNGR (IFNGR1 + IFNGR2) |
| IL10 | N | IL10R (IL10RA + IL10RB) |
| IL11 | N | IL11R (IL11Ra + gp130) |
| IL12B | N | IL12R (IL12RB1+IL12RB2), IL23R (IL12RB1 + IL23R) |
| IL18 | unknown | IL18R (IL18a + IL18b) |

| | | |
|---|---|---|
| IL1A | N | IL1R1, IL1R2 |
| IL1RN | N | IL1R1, IL1R2 |
| IL6 | N | IL6R (IL6R+ gp130) |
| IL7 | unknown | IL7R(IL7a+IL7b) |
| TNF | Y | TNFR1, TNFR2 |
| TNFSF10 (TRAIL) | N | DR4 (TNFRSF10A), DR5 (TNFRSF10B), DCR1 (TNFRSF10C), DCR2 (TNFRSF10D), OPG (TNFRSF11B) |
| TNFSF13B (BAFF) | N | BAFF-R, TACI, BCMA |

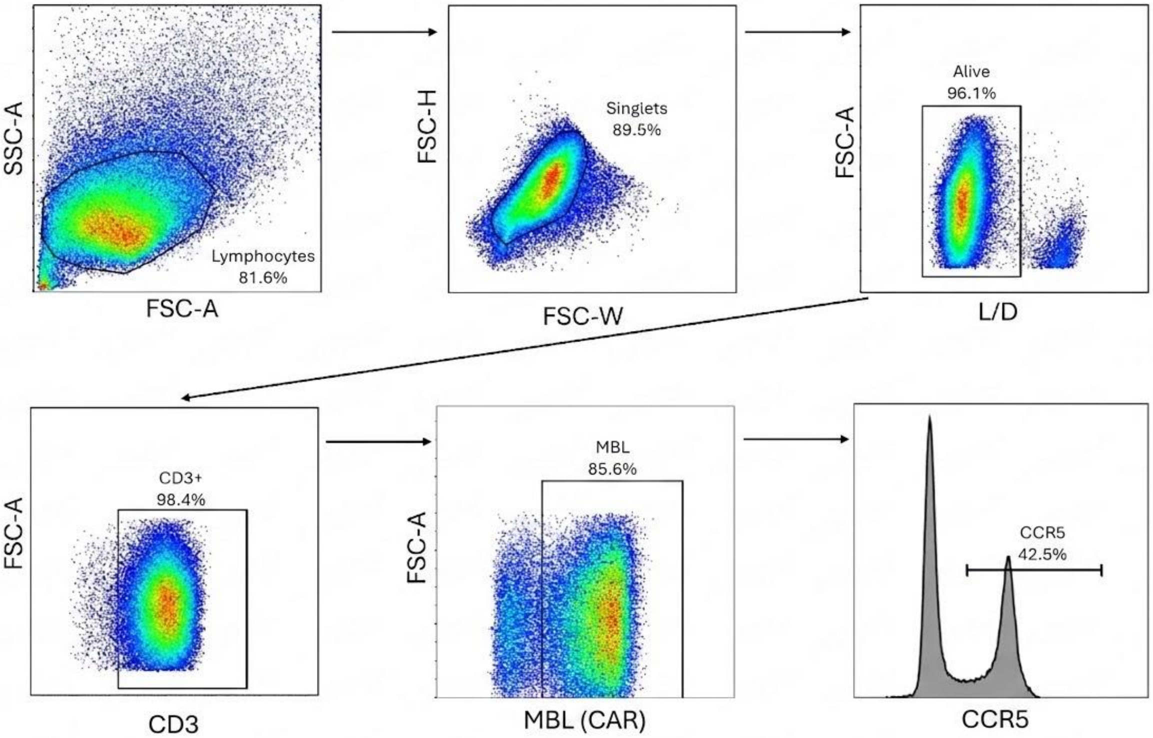


**Fig S3: flow cytometry gating strategy.** Cells were gated on lymphocytes, singlets, alive, CD3+, MBL+ (Or other markers for other constructs, see methods), and CCR5+ (either through MBL, or through CD3+ where noted in the text).

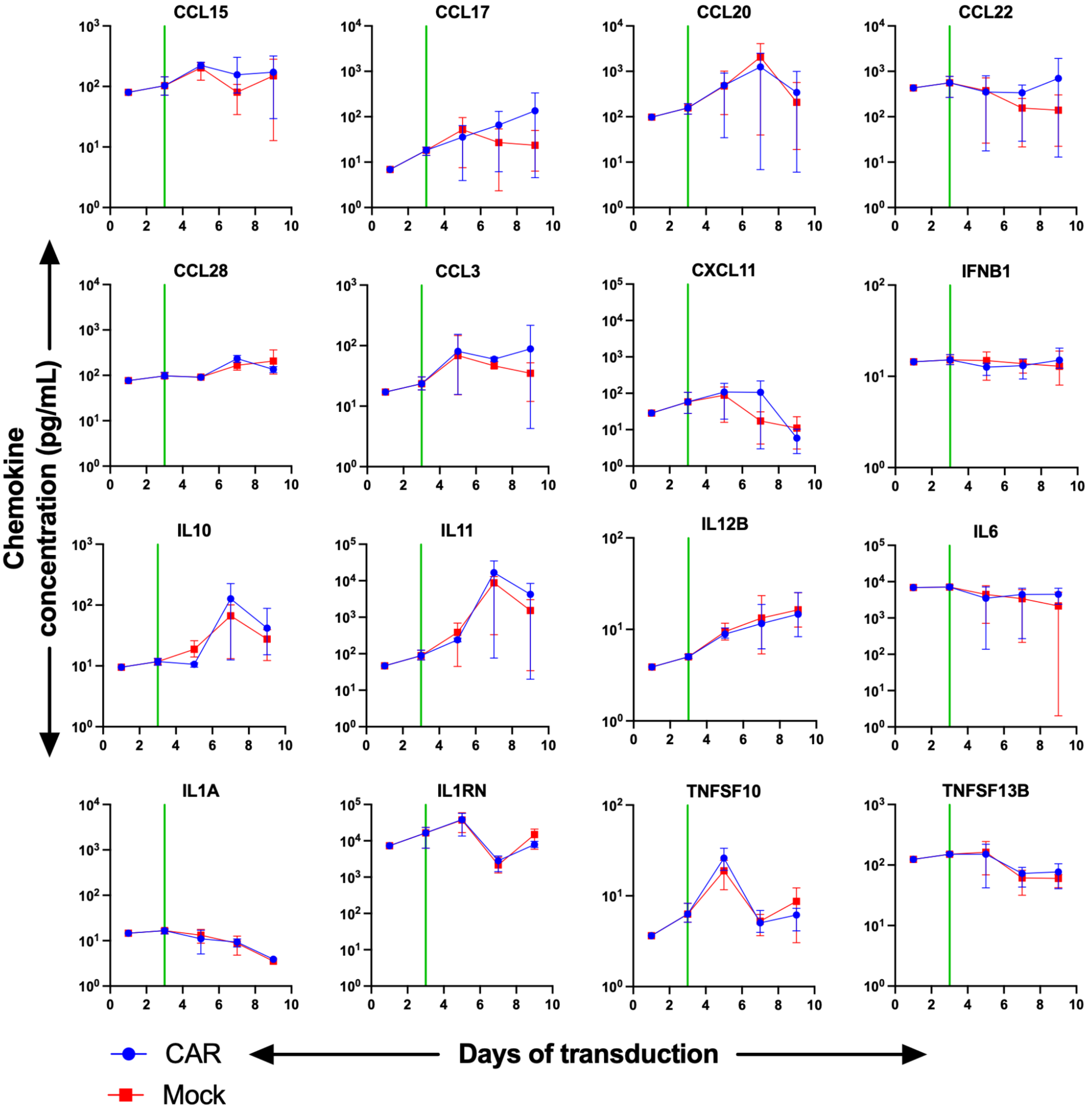


**Figure 6: Additional NF-κB-associated cytokine levels after transduction.** Cytokine levels in the culture medium of HIV CAR/CXCR5 or Mock T cells over time were detected by nELISA. Green lines indicate the day of transduction.
